# Gene-specific sensitivity to available RNA polymerase concentration shapes bacterial cell-cycle-dependent transcription

**DOI:** 10.64898/2026.12.20.775542

**Authors:** Michael Sheinman, Andrew Pountain, Ido Golding, Ariel Amir

## Abstract

Chromosome replication doubles gene dosage, yet bacterial transcription often departs from the dynamics expected from dosage alone. We develop a model that combines gene dosage with a gene-specific sensitivity to the available RNA polymerase (RNAP) concentration. Fitted to single-cell RNA-sequencing data from *E. coli* and *S. aureus*, it captures the cell-cycle expression profiles of most transcriptional units without cell-cycle-dependent promoter parameters. Transcriptional units divide roughly evenly between an RNAP-sensitive and an RNAP-saturated regime; neither alone describes the transcriptome. The inferred available RNAP concentration is non-monotonic and is predicted by a model in which ribosomal RNA synthesis keeps pace with cell growth while the dosage of its operons increases in steps: each replication of a ribosomal RNA operon lowers the polymerase concentration available to the rest of the transcriptome. Chromosome replication thus shapes transcription through both gene dosage and the availability of a shared transcriptional resource, whose effect differs among genes.

## I. INTRODUCTION

Bacterial homeostasis is typically discussed in terms of how cells respond to external stimuli and fluctuations to maintain balanced growth and survival [1, 2]. Yet even in a constant environment, a growing bacterial cell experiences substantial internal perturbations. Most notably, each chromosomal locus is typically replicated once during the cell cycle. Because replication doubles the gene copy number, it is expected—in the absence of dosage compensation—to produce an instantaneous twofold increase in the transcription rate. We take this unbuffered gene-dosage model as the simplest baseline for bacterial transcription [3–8]; unlike in budding yeast [9], genome-wide active buffering of replication-induced dosage changes has not been established in bacteria [10], although locus-specific buffering mechanisms are known [11]. Assuming a cell-cycle-independent mRNA degradation rate, the stepwise increase in transcription produces a canonical, well-characterized monotonic expression profile [12, 13]. Surprisingly, the mRNA copy numbers of numerous *E. coli* genes deviate from this canonical behavior and exhibit non-monotonic dynamics over the cell cycle [8, 13, 14].

Two classes of explanation for this phenomenon, which are not mutually exclusive, were discussed in Ref. [13]:

### a. Replication-triggered transient changes in transcription

The passage of the replication machinery through a gene may transiently alter its transcription rate, for instance through the displacement of transcription factors [14, 15] or changes in DNA supercoiling [16, 17]; Ref. [8] modeled such effects as a rescaling of the transcription rate by a constant factor for a fixed time after the replication of the gene. An extension of our model, introduced below, that includes such transients is tested in Section III F.

### b. RNA polymerase (RNAP) competition during genome replication

This competition is mediated by the concentration of available RNAP holoenzymes, R_*f*_, and possibly by other shared transcriptional resources [13, 18, 19]: The replication of a highly transcribed gene increases the demand for RNAP and thereby reduces R_*f*_ . This effect is expected to be most pronounced for the ribosomal *rrn* operons, which account for a large fraction—and, under fast growth, the majority— of transcriptionally active RNAPs in *E. coli* [20]. The replication of an *rrn* operon may therefore transiently reduce the available RNAP concentration and consequently the transcription rates of other genes.

RNAP competition can give rise to non-canonical behavior only in genes whose transcription is sensitive to changes in R_*f*_ . This sensitivity depends on the step that limits initiation at the promoter: If initiation is limited by RNAP binding, its rate responds to R_*f*_; if it is limited by downstream steps such as isomerization or promoter escape, the rate is largely unaffected [21]. These two cases correspond to the limiting regimes described in Refs. [13, 18]: at low available RNAP concentration the initiation rate is approximately proportional to R_*f*_ (regime I), whereas at high concentration the promoter is saturated and the rate is insensitive to R_*f*_ (regime II). The regime is thus a property of the promoter; for brevity, we say that a gene is in regime I or II when its promoter is. The cell-cycle expression profiles of genes in the two regimes are illustrated in Fig. 1: for a given cell-cycle profile of the available RNAP concentration, *R*_*f*_ *(t)* [Fig. 1(a)], the expression of a regime-II gene follows the canonical dosage-driven profile [Fig. 1(c)], whereas that of a regime-I gene responds to *R*_*f*_ (t), as well as to the dosage step, and can therefore be non-monotonic [Fig. 1(b)]. Where a gene lies between the two regimes depends on the properties of its promoter. Refs. [13, 18, 22] assumed the same RNAP binding, unbinding and escape rates for all promoters and placed all of them in regime I [see, e.g., Eq. (21) of Ref. [13] and Eq. (8) of Ref. [22]]. Here we relax this assumption and allow individual promoters to occupy different positions along the crossover between the two regimes, in the spirit of Ref. [23].

**FIG. 1.**
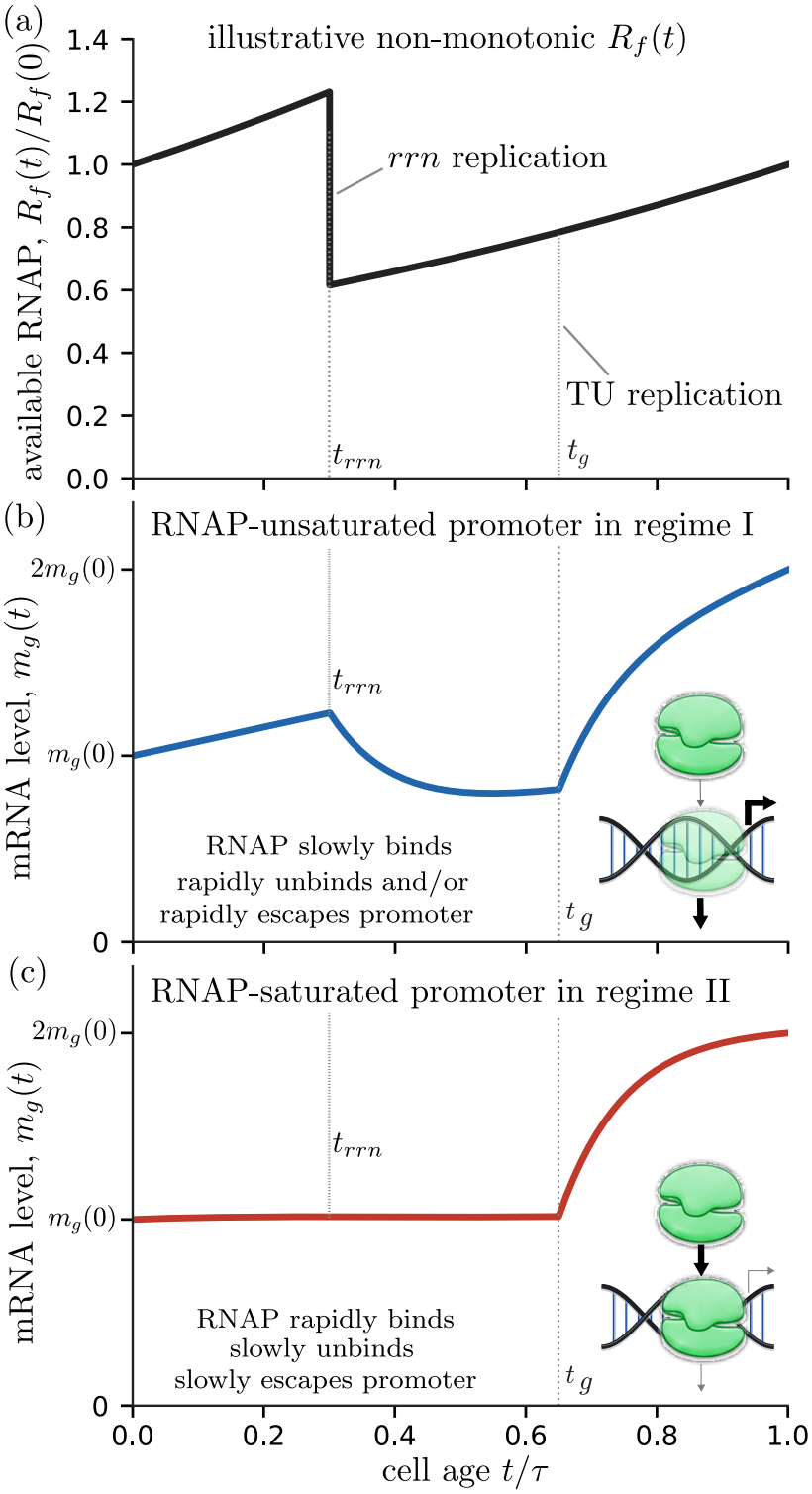
The two transcriptional regimes. (a) Illustrative cell-cycle profile of the available RNAP concentration, *R*_*f*_ (t), for a cell with a single *rrn* operon per genome: *R*_*f*_ increases exponentially with cell growth and halves when the operon is replicated at *t*_*rrn*_ (Section III C). (b, c) mRNA level, *m*_*g*_ *(t)*, of a transcriptional unit (TU, a term that covers both multi-gene operons and standalone single genes) replicated at *t*_*g*_, computed from the model of Section II with the *R*_*f*_ *(t)* of panel (a). (b) A TU in regime I, with an unsaturated promoter: its expression responds to *R*_*f*_ *(t)*, as well as to the dosage step at *t*_*g*_. (c) A TU in regime II, with a saturated promoter: its expression is insensitive to *R*_*f*_ *(t)* and shows the dosage step alone. The insets sketch the binding of RNAP to the promoter, its unbinding and its escape into transcription, with the thickness of each arrow proportional to the rate; the transparency of the RNAP indicates its mean occupancy of the accessible promoter, low in regime I and close to one in regime II. Here *γ*_*g*_ = 10/*τ* and *K*_*g*_ = 20*R*_*f*_ (0) for (b) and *K*_*g*_ = 0.005 *R*_*f*_ (0) for (c).

Whether RNAP competition shapes cell-cycle-dependent transcription therefore comes down to two questions: whether the available RNAP concentration varies appreciably over the cell cycle, and in which regime the promoters operate. On the first question, a simple argument shows that changes in *rrn* dosage can substantially change the available RNAP concentration. Ribosome abundance, and with it the amount of rRNA, grows approximately exponentially over the cell cycle [24], whereas the *rrn* dosage increases in steps. If the *rrn* promoters are not saturated (see the evidence below), the rate of rRNA transcription is proportional to the product of *R*_*f*_ and the *rrn* dosage; for this rate to grow smoothly, *R*_*f*_ must decrease whenever an *rrn* operon is replicated, by the factor by which the dosage increases. The replication of one of the seven *E. coli rrn* operons raises the *rrn* dosage from seven to eight copies and thus reduces *R*_*f*_, and with it the transcription of the genes sensitive to *R*_*f*_, by the factor 7/8, that is, by approximately one eighth; where several *rrn* operons cluster near the origin and are replicated within a short interval, as in *E. coli*, the effect is accentuated. Figure 1(a, b) illustrates this for a single *rrn* operon, whose replication halves *R*_*f*_.

On the second question, the *rrn* promoters are the best-studied case. Considerable evidence indicates that they are in the unsaturated regime I under normal growth conditions [25–31]; the most direct comes from single-molecule tracking, which showed that the deletion of *rrn* operons redistributes RNAP to the remaining *rrn* operons [31]. Less is known about other promoters; the central question for our purposes is whether different promoters operate in different regimes under the same physiological conditions. The available evidence, reviewed in Supplementary Note 1, indicates that they do. Transitions from regime I to regime II have been demonstrated *in vitro* by varying the RNAP concentration [21, 32, 33]; *in vivo*, changes in growth conditions or RNAP availability have been suggested to drive some promoters towards saturation [30, 34, 35], RNAP overproduction saturates some promoters much more easily than the *rrn* promoters [28], and constitutive promoters differ in how close to saturation they are at fast growth [36]; in mammalian cells, titration of RNAPII elicits heterogeneous responses across genes [37].

The regime of a promoter cannot, however, be read off the expression level of its gene or its RNAP occupancy (Supplementary Note 1): the promoter of a highly expressed gene can be unsaturated, as the *rrn* promoters are; that of a weakly expressed gene can be saturated if the transition from RNAP binding to productive elongation is slow [38, 39]; and a saturated promoter can have a low occupancy if it is accessible to RNAP only part of the time [40–44]. The regime of a promoter must therefore be inferred from its response to changes in *R*_*f*_ .

Despite numerous individually studied examples, the genome-wide distribution of bacterial promoters across regimes I and II remains unknown. Likewise, the magnitude of the replication-driven variation in *R*_*f*_ and its contribution to genome-wide cell-cycle expression profiles have not been quantified. Answering either question from expression data is hampered by gene-specific regulation: a gene under explicit cell-cycle-dependent control changes its expression for reasons unrelated to *R*_*f*_, and such changes can mimic or mask a response to RNAP availability. One must therefore also establish which genes cannot be described by a passive, regulation-free model.

Here, we formulate a transcription model that combines gene dosage with a gene-specific sensitivity to *R*_*f*_, while deliberately excluding any explicit cell-cycle dependence of the promoter parameters; gene-specific regulation then shows up as a failure of the model for the affected genes. To test the model, we use recently published high-throughput single-cell RNA-sequencing data for *E. coli* and *S. aureus* [8]. In Ref. [8], these data were used to order cells along the cell cycle and reconstruct genome-wide expression profiles. Here we fit our model directly to the single-cell counts, treating the age of each cell as a latent variable, and use it to infer promoter-specific RNAP sensitivities, quantify the contribution of RNAP competition, and identify genes whose expression requires additional regulation. We now turn to the model of transcriptional activity during the bacterial cell cycle.

## II. MODEL

We analyze inferred transcriptional units (TUs) rather than individual genes. This aggregation reduces measurement noise by combining genes expected to share similar transcriptional and cell-cycle dynamics. In *E. coli*, these TUs correspond to annotated operons in <monospace>RegulonDB </monospace> [45]; in *S. aureus*, they are operationally defined groups of genes inferred from the genome annotation (see Methods). In the following, the index *g* denotes a TU. We do not consider alternative promoters: each TU is assumed to be transcribed from a single promoter under the given growth condition, so that the regime of a TU is that of its promoter.

We study how average TU expression varies over the bacterial cell cycle under fixed growth conditions. We model *m*_*g*_ (t), the number of transcripts associated with TU *g* averaged over cells of age t, where *t* = 0 denotes cell birth and *t* = *τ* cell division; all cells are assumed to divide at the same age *τ* . By fitting the model to empirical data, we aim to infer parameters that characterize global transcription dynamics over the cell cycle and identify factors limiting transcription of individual TUs.

To model transcription, we use a Michaelis–Menten-like description of promoter activity, in which RNAP is the enzyme, the promoter of TU *g* is the substrate, and the RNA transcript is the product. This description follows the kinetic analysis of initiation in Refs. [46, 47], in which RNAP binding to the promoter and the subsequent isomerization and escape are separate steps with their own rate constants (for a recent account of initiation kinetics see Ref. [48]); the same occupancy formalism underlies the thermodynamic models of transcriptional regulation [49, 50] and the models of competition between promoters for RNAP and *σ* factors [51, 52]. The specific form used here, with a global available-RNAP concentration and a promoter-specific saturation constant, follows Ref. [18]. Within this model, we define *(i)* the association rate constant between available RNAP and the promoter of TU 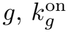 *(ii)* the rate at which promoter-bound RNAP dissociates from the promoter, 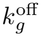 *(iii)* the rate at which promoter-bound RNAP escapes the promoter and enters productive elongation, Γ_*g*_; *(iv)* the degradation rate of transcripts associated with TU *g, γ*_*g*_ ; and *(v)* the probability that the promoter is in an accessible state that admits RNAP binding, *f*_*g*_, as in the two-state promoter models of Refs. [40, 42, 44, 53]. The data constrain *f*_*g*_ only through the product *f*_*g*_ Γ_*g*_; we keep it in the model because it separates the regime of a promoter from its occupancy.

We assume that these parameters are time independent within a fixed growth condition. In contrast, the rate at which an unoccupied accessible promoter becomes bound by RNAP is time dependent and is given by 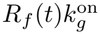, where *R*_*f*_ (t) is the concentration of available RNAP [54], which may vary during the cell cycle. Elongation and termination are not modeled: a transcript is counted from the moment of promoter escape and is subject to degradation, at rate *γ*_*g*_, from that moment on. Elongation of a TU of a few kilobases at 40—90 nt/s [20, 55] takes under two minutes, short compared with the cell cycle; its only effect in the model is to delay the profile of a TU by its elongation time, which is partially absorbed by the TU’s fitted replication time. The model is summarized schematically in Fig. 2(a).

**FIG. 2.**
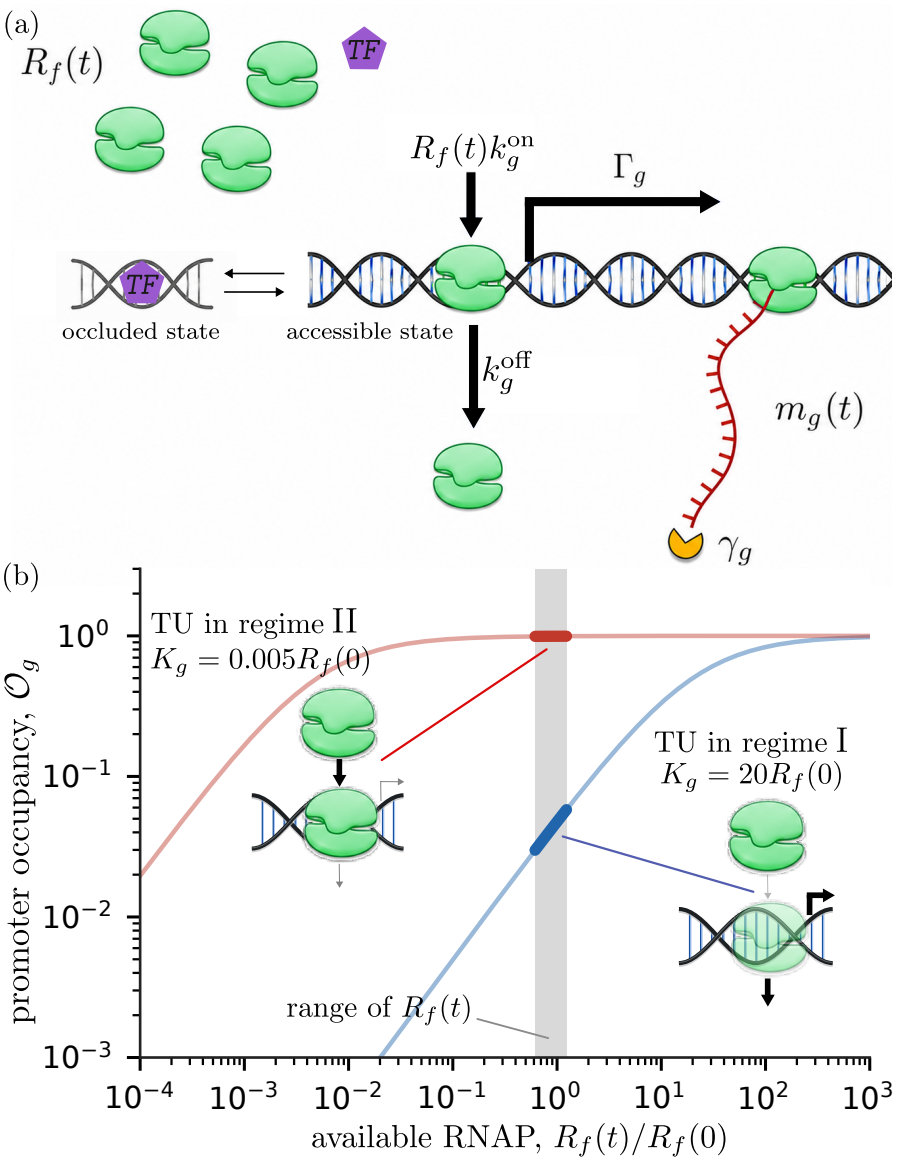
Michaelis–Menten-like model of transcription of TU *g*. (a) Schematic of the model. When the promoter is accessible, available RNAP binds it at rate 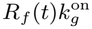. Promoter-bound RNAP either dissociates at rate 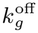 or initiates productive transcription at rate Γ_*g*_, and the resulting transcripts are degraded at rate *γ*_*g*_ . The promoter is accessible with probability *f*_*g*_ ; the schematic shows one possible switching mechanism, in which a repressive transcription factor (TF, violet pentagon) binds to and unbinds from the promoter. Not shown is the replication of the corresponding DNA locus, which doubles its dosage, *d*_*g*_ (*t*). (b) Promoter occupancy, Eq. (1), as a function of the available RNAP concentration for the two TUs of Fig. 1(b,c), which differ only in their saturation constant *K*_*g*_ and both have *f*_*g*_ = 1. The shaded band marks the range spanned by *R*_*f*_ (*t*) during the cell cycle [Fig. 1(a)], and the thick segments mark the corresponding range of occupancies: in regime I the occupancy is proportional to *R*_*f*_, whereas in regime II it is saturated. The insets depict the hierarchy of rates underlying each regime, with arrow thickness indicating the magnitude of the rate.

As with any enzyme-catalyzed reaction, the Michaelis– Menten-like description above simplifies a multistep process involving RNAP binding to the promoter, isomerization to an open complex, and promoter escape into productive elongation [56]. We coarse-grain all steps between promoter binding and the onset of elongation into a single effective step with rate Γ_*g*_. Gene-specific variation in Γ_*g*_ can arise from differences in promoter sequence, which may also affect RNAP–promoter affinity and hence 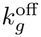 [38, 48, 57—60]. The effective rate Γ_*g*_ may also be influenced by small molecules such as ppGpp and initiating nucleotides, as well as by transcription factors, *σ*-factors, transcription elongation factors, and nucleoid-associated proteins; see Ref. [39] and references therein.

As discussed above, following Ref. [18], we define transcriptional regimes I and II, which differ in how promoter occupancy depends on the available RNAP concentration. Two time scales enter the promoter dynamics. While the promoter is accessible, its occupancy relaxes on the time scale 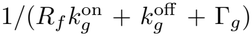, which is seconds to a minute for promoters characterized *in vitro* [21, 47, 56], short compared with the cell cycle; the occupancy of an accessible promoter therefore follows *R*_*f*_ (*t*) quasi-statically. Switching between the accessible and occluded states can be much slower, minutes to tens of minutes [40, 42, 43], but it need not be fast: *m*_*g*_(*t*) is an average over cells of the same age, and as long as the switching rates do not depend on age, the probability that a promoter is accessible equals *f*_*g*_ at every age. The occupancy averaged over cells of age *t* is then

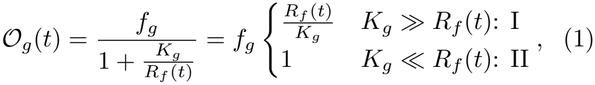

where 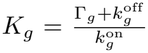 is the Michaelis–Menten saturation constant governing RNAP binding and transcription initiation at promoter *g*. In the limit 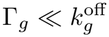, it reduces to the equilibrium dissociation constant.

The dimensionless ratio *R*_*f*_ (*t*)*/K*_*g*_ determines the sensitivity of each TU to RNAP availability, as illustrated in Fig. 2(b) for two TUs that differ only in *K*_*g*_. TUs with *R*_*f*_ (*t*) ≪ *K*_*g*_ are in regime I, in which promoter occupancy is approximately proportional to *R*_*f*_ (*t*). By contrast, TUs with *R*_*f*_ (*t*) ≫ *K*_*g*_ are in regime II: the promoter is RNAP-saturated whenever it is accessible, its mean occupancy approaches *f*_*g*_, and transcription becomes insensitive to *R*_*f*_ (*t*). Because *K*_*g*_ depends on 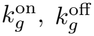, and Γ_*g*_, different TUs can respond differently to the same cell-cycle variation in *R*_*f*_ (*t*) [shaded band in Fig. 2(b)]. Predicting their expression therefore requires determining the regime, or more generally the value of *K*_*g*_, for each TU.

The mRNA production rate of TU *g* is given by *d*_*g*_(*t*)*O*_*g*_(*t*)Γ_*g*_, where *d*_*g*_(*t*) denotes its DNA dosage. Including mRNA degradation, the transcript number averaged over all cells of age *t* satisfies

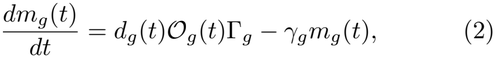

together with the boundary condition *m*_*g*_(*τ* ) = 2*m*_*g*_(0). If the locus corresponding to TU *g* is replicated at time *t*_*g*_, its dosage doubles, such that *d*_*g*_(*t > t*_*g*_) = 2*d*_*g*_(*t < t*_*g*_). We assume that DNA replication follows the Cooper–Helmstetter model of cell-cycle progression [61] (see Methods).

Using Eqs. (1,2), we obtain an exact analytic solution for the expression of TU *g* during the cell cycle:

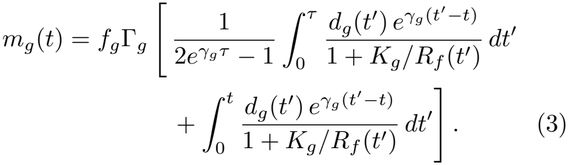

Examples of this solution in the two limiting regimes are shown in Fig. 1(b,c).

### A. Inferring the model parameters

To infer the model parameters, we fit Eq. (3) to the single-cell RNA-sequencing data of Pountain *et al*. [8], who sequenced the transcriptomes of 57,417 *E. coli* and 49,307 *S. aureus* cells growing exponentially in rich medium. The authors found that the transcriptomes of the cells change continuously along the cell cycle. Because the fraction of a cell’s mRNA that is captured varies strongly from cell to cell, the counts determine not the mRNA numbers *m*_*g*_(*t*) themselves but the mRNA fractions, *ψ*_*g*_(*t*) = *m*_*g*_(*t*)*/* ∑_*h*_ *m*_*h*_(*t*), the share of TU *g* in the total mRNA of a cell of age *t*. We use these cell-cycle changes and our model to infer each cell’s age and the parameters of the model. The inference is described in full in the Methods and the Supplementary Information; a few aspects deserve mention here.

Some fitting parameters are TU-specific: *(i) K*_*g*_, *(ii)* the effective production scale *f*_*g*_Γ_*g*_, and *(iii) γ*_*g*_. Other parameters are global: *(i)* the DNA replication period, *C*; *(ii)* the time between replication termination and cell division, *D*; and *(iii)* the time-dependent concentration of available RNAP, *R*_*f*_ (*t*). Using *C* and *D*, together with the experimentally measured cell-cycle duration *τ* [8] and the chromosomal positions of TUs, we determine the replication time of each TU and its dosage profile *d*_*g*_(*t*). Unlike Ref. [8], we do not assign each cell a single age. We treat the age of each cell as an unknown and fit the model directly to the counts of all cells, with the age of every cell integrated out over its posterior distribution (an expectation–maximization algorithm [62]); assigning ages first and averaging afterwards distorts the inferred *R*_*f*_ (*t*) (Methods, Cell ages as latent variables).

In addition, *K*_*g*_ and *R*_*f*_ (*t*) are not inferred from the same cells. The reason is that only a limited number of transcripts of each TU are captured, so that its empirical profile deviates at random from its true profile. If *K*_*g*_ and *R*_*f*_ (*t*) are inferred from the same cells, each TU can use its *K*_*g*_ to fit the shared curve to these random deviations, and the fit returns a reproducible but spurious *R*_*f*_ (*t*) even when the input *R*_*f*_ is constant (Methods, Cell-split estimation of *R*_*f*_ (*t*)). We therefore fit *K*_*g*_ on a random half of the cells and *R*_*f*_ (*t*) on the other half with *K*_*g*_ fixed; the halves are then swapped and the two curves averaged.

We tested the inference on synthetic datasets. These are simulated populations of cells with the parameters of the fit, the same numbers of cells and counts per cell as the real data, and ages drawn from the exponential steady-state age distribution [63]; *R*_*f*_ (*t*) is set either to a constant (negative control) or to the prediction of Eq. (6) below (positive control). In both organisms the inference returns a constant input as a constant (to within 1%) and returns the predicted non-constant input with its shape (correlation at least 0.90 with the input); see Supplementary Note 3 and Fig. S3.

## III. RESULTS

### A. The TU expression profiles follow gene dosage and require a varying available RNAP concentration

Figures 3 and S1 give a bird’s-eye view of the fit: the empirical and model profiles of all TUs, as mRNA fractions and as mRNA numbers, respectively. The empirical profiles are the counts of all cells averaged over the inferred age distribution of each cell (see Methods). The model captures the expression changes that follow gene dosage, the dominant feature of the heatmaps: the expression of each TU rises after the predicted replication of its locus (dashed curves). The second ingredient of the model, the modulation of the RNAP-sensitive TUs by *R*_*f*_ (*t*), is a weaker signal, which cannot be judged by eye on these plots.

**FIG. 3.**
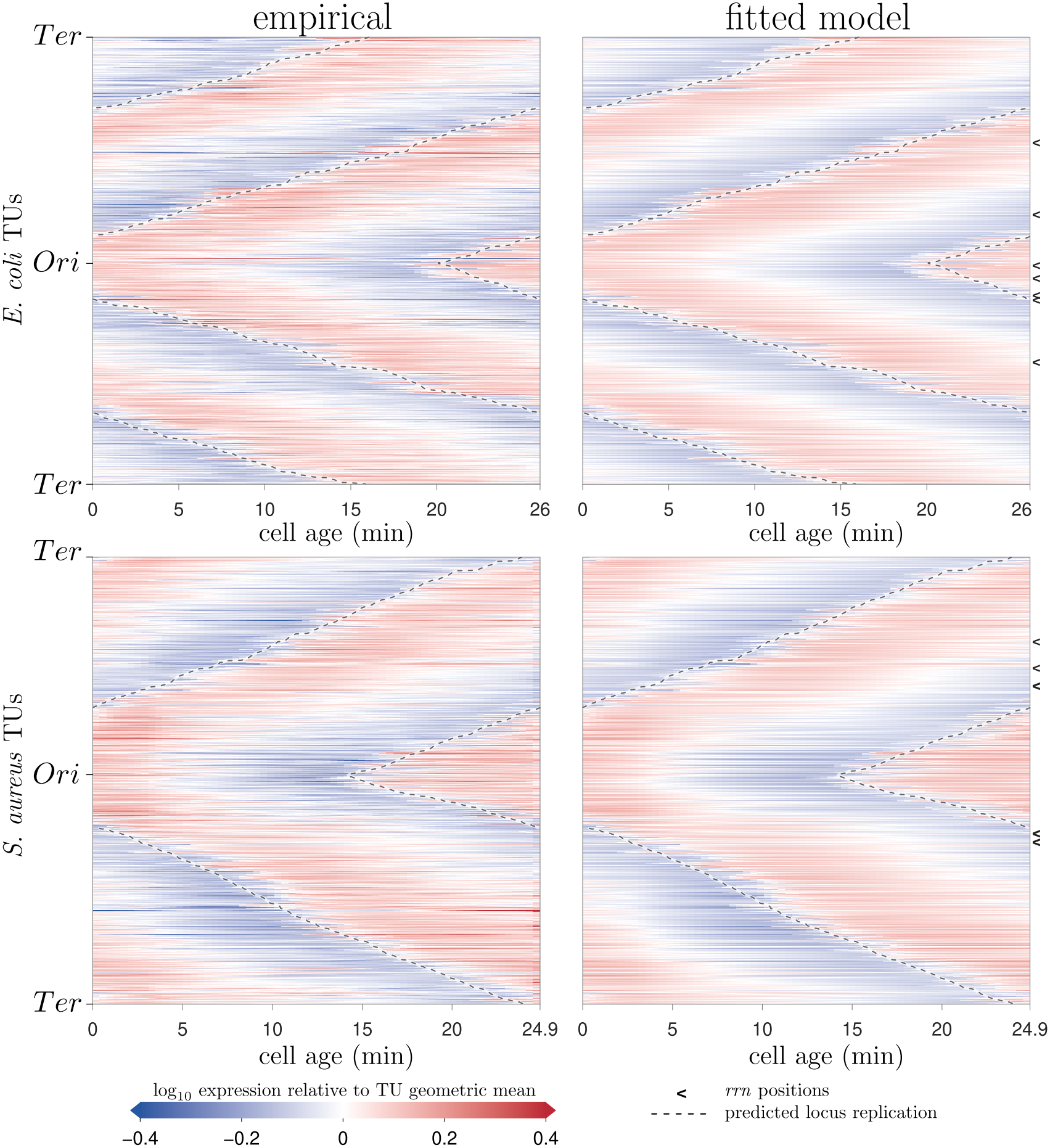
Genome-wide dynamics of mRNA fractions across the cell cycle. Top row: *E. coli* (1134 TUs); bottom row: *S. aureus* (968 TUs). The left and right columns show the empirical profiles of the mRNA fraction of each TU, *ψ* _*g*_ (*t*) (its share of the total mRNA of a cell of age *t*), obtained by averaging the counts of all cells over the inferred age distribution of each cell (see Methods), and the model profiles, respectively. Each row of a heatmap is one TU; TUs are ordered from top to bottom by increasing genome coordinate, starting at *Ter*, so that equal row spacing represents TU rank rather than physical genomic distance. Colors show the expression relative to the geometric mean of each TU over the cell cycle, log_10_ *ψ*_*g*_ (*t*) − ⟨log_10_ *ψ*_*g*_ ⟩. Dashed curves mark the replication time of each locus predicted by the Cooper–Helmstetter model from its chromosomal position and the fitted *C* and *D*. Arrowheads on the right mark the TUs nearest to the *rrn* operons.

The canonical model, in which gene dosage alone shapes the profiles, is the special case of our model with a constant *R*_*f*_ (equivalently, with every TU in the RNAP-saturated regime II); it gives a visually similar agreement (Fig. S2). The need for a non-constant *R*_*f*_ (*t*) must therefore be established formally. The full comparison is given in the Methods (Evidence for a non-constant *R*_*f*_ (*t*)); in brief, the full model has 14 more free parameters than the canonical one (the curve log *R*_*f*_ (*t*) is described by its values at 15 points along the cell cycle, with linear interpolation between them; since its mean is fixed, this leaves 14 free parameters). These parameters raise the marginal log-likelihood by about 400 in *E. coli* and 960 in *S. aureus*, far above the Bayesian information criterion penalty [64] of 14 ln(number of cells) ≈ 140. As a direct check, we asked how large a gain would arise by chance if *R*_*f*_ were in fact constant. To this end, for each organism 50 synthetic populations of cells were simulated from the fitted canonical model (Methods, Synthetic cells), and each was fitted with both the canonical and the full model. In none of them does the gain exceed 16, far below the gains found in the real data. The data therefore support an *R*_*f*_ (*t*) that varies over the cell cycle.

### B. The fit recovers the Cooper–Helmstetter parameters

The Cooper–Helmstetter parameters are fitted together with all other parameters (see Methods). For *E. coli* (*τ* = 26 min) they are *C* = 48.1 ± 0.1 min and *D* = 9.9 ± 0.1 min, and for *S. aureus* (*τ* = 24.9 min) *C* = 34.7 ± 0.1 min and *D* = 0.9 ± 0.1 min; the errors are the spread over 50 synthetic replicates, which recover their input values to within 1 min, and the two halves of the cells and five random splits of the cells agree to within 0.2 min (Supplementary Note 2). The canonical model, with a constant *R*_*f*_, gives nearly the same values (*C* = 48.2 and *D* = 9.6 min in *E. coli, C* = 34.3 and *D* = 0.6 min in *S. aureus*): *C* and *D* are set by the timing of the dosage steps, which the two models share, and therefore depend little on whether *R*_*f*_ varies.

The *E. coli* estimate for *C* agrees with the *C* ≈ 50 min that Pountain *et al*. [8] inferred from the same data; it is somewhat longer, and *D* somewhat shorter, than the *C* ≈ 42 min and *D* = 14–22 min values measured in earlier studies of fast-growing *E. coli* [61, 65], but the initiation age they imply, 20 min after birth, lies within the range of these values. The *S. aureus D* is less well determined. It enters the model only modulo *τ*, so that the fitted value shows only that termination and division are close to each other, without telling which comes first. Moreover, it follows the division angle used to initialize the cell ages, which, unlike in *E. coli*, has no independent check in *S. aureus*. Microscopy of chromosome segregation in *S. aureus* [66] implies a longer *D*, of about 8 min, and a *C* of about 33 min, close to ours. When the fit is forced to this *D*, the log-likelihood drops by about 540, a small but significant decrease (less than a third of the gain of a varying *R*_*f*_ (*t*) over a constant one). The solution is otherwise the same one, shifted along the cell cycle: the inferred cell ages, the replication times and *R*_*f*_ (*t*) all move together by the change in *D*, so that the drops of *R*_*f*_ (*t*) remain at the replication of the *rrn* operons. The amplitude of *R*_*f*_ (*t*) and the regimes of most TUs are unchanged, and *R*_*f*_ (*t*) still follows Eq. (6), although less closely (correlation 0.81 instead of 0.91; Supplementary Note 2).

### *C. rrn* dosage is the main determinant of the available RNAP concentration

The available RNAP concentration inferred by the fit, *R*_*f*_(*t*), depends non-monotonically on cell age (upper panels of Fig. 4). To interpret this dependence, we derive below the *R*_*f*_(*t*) expected if ribosome growth is homeostatic.

**FIG. 4.**
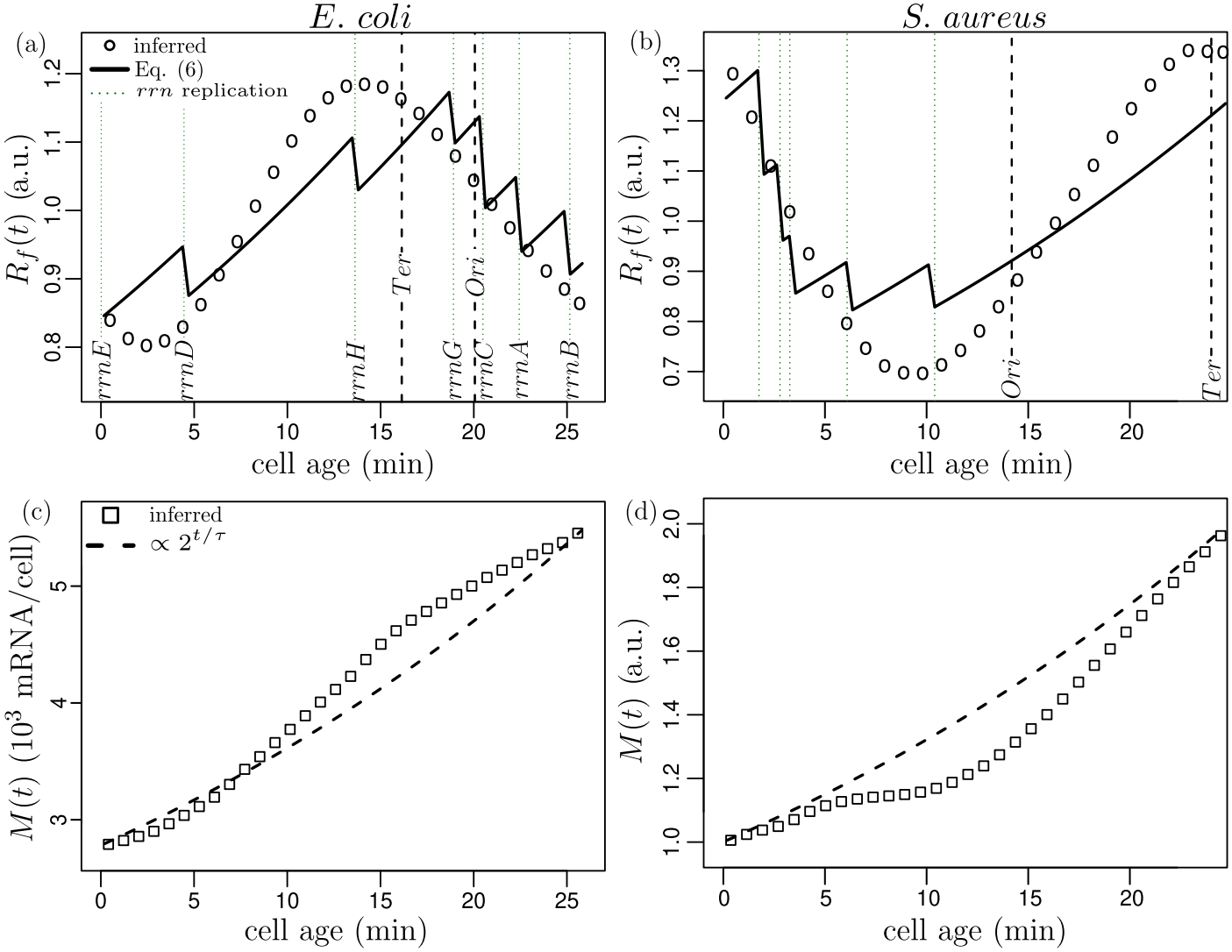
Available RNAP concentration and total mRNA abundance across the cell cycle. (a,c) *E. coli*; (b,d) *S. aureus*. (a,b) The inferred *R*_*f*_(*t*) (circles) and the prediction of Eq. (6) (line), both scaled to unit cell-cycle mean. Dotted vertical lines mark the replication times of the *rrn* operons (named for *E. coli*), dashed lines the start and the end of chromosome replication. (c,d) The total mRNA abundance (excluding rRNA and mRNA of ribosomal proteins) implied by the model profiles, *M*(*t*) = ∑_*g*_ *m*_*g*_(*t*) (squares), in mRNA copies per cell for *E. coli*, where the smFISH measurements set the absolute scale (Methods), and relative to its value at birth for *S. aureus*, compared with exponential growth, ∝ 2^*t*/*τ*^ (dashed line). The error of the inferred curves, estimated from 50 synthetic replicates, is discussed in Supplementary Note 3 and presented in Fig. S11.

Let us assume that ribosome abundance, and hence the number of rRNA molecules per cell, *r*(*t*), grows exponentially over the cell cycle [24]:

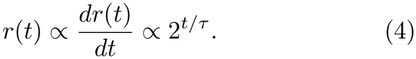

We further assume that *rrn* promoters operate in regime I [27, 30, 31, 34] (see the evidence reviewed in the Introduction and Supplementary Note 1). In this unsaturated regime, the total rRNA transcription rate satisfies

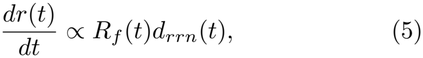

where *d*_*rrn*_(*t*) is the total dosage of the *rrn* operons. It follows that

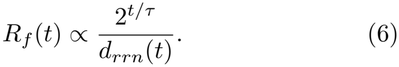

Equation (6) does not specify the mechanism that maintains homeostasis; it states only how *R*_*f*_(*t*) must vary for rRNA synthesis to grow smoothly while the *rrn* dosage increases in steps. For a single *rrn* operon, the result is the sawtooth profile of Fig. 1(a); with several operons (seven in *E. coli* and five in *S. aureus*) replicated at different times, each replication produces a smaller drop (see Fig. 4). As for the mechanism, homeostasis would require no active regulation if most of the RNAP in the cell were engaged in rRNA transcription: the number of RNAPs transcribing the *rrn* operons would then be set by the total number of RNAPs, which we assume to grow in proportion to the cell volume, as 2^*t*/*τ*^ (as expected for a stable protein whose concentration is maintained during balanced growth), and, since for promoters in regime I this number is proportional to *R*_*f*_(*t*)*d*_*rrn*_(*t*), Eq. (6) would follow from the finite RNAP pool alone. This is not the case, however: although the *rrn* operons engage the majority of the transcribing RNAPs at fast growth, only about 30% of the RNAP in the *E. coli* cell is transcribing at all. The agreement of the inferred *R*_*f*_(*t*) with Eq. (6), shown below, therefore suggests that an active mechanism maintains the homeostasis of rRNA synthesis.

As shown in Fig. 4, Eq. (6) appears to capture the inferred cell-cycle dependence of *R*_*f*_(*t*) in both organisms: the Pearson correlation between the inferred and the predicted curves is 0.86 (*E. coli*) and 0.91 (*S. aureus*), and the curves inferred independently from the two halves of the cells nearly coincide. This supports our hypothesis that *rrn* dosage is the main determinant of the available RNAP concentration.

The total mRNA abundance implied by the fit, *M*(*t*), is shown in the lower panels of Fig. 4. In both *E. coli* and *S. aureus* it departs from exponential growth. Note that *M*(*t*) does not include the mRNA of the ribosomal-protein TUs: these are excluded from the fit, because they are so abundant that they would dominate it (Methods, Selection of the TUs). This behavior is inferred from the model profiles rather than measured, and it cannot be checked against the sequencing data, because the total number of transcripts detected in a cell reflects mainly the cell-to-cell variation of the capture efficiency, and not the mRNA content of the cell. For *E. coli*, averaging *M*(*t*) over the age distribution of an exponentially growing population gives about 4 × 10^3^ mRNA molecules per cell (Methods). This is about half of the 7.8 × 10^3^ molecules per cell estimated for the same medium in Ref.. At least two factors contribute to the difference. First, *M*(*t*) does not include the ribosomal-protein TUs, which alone account for about a third of all counts, nor the weakly expressed and noisy TUs that were excluded from the fit. Second, the absolute scale of *M*(*t*) rests on smFISH measurements of only six genes, and is therefore uncertain.

### D. Analysis of individual TU profiles and their goodness of fit

To identify the TUs that the model does not describe, we use a goodness-of-fit test, which compares the deviation of each TU from the model with the deviations that the inference produces on synthetic replicates of the model. The significance of a deviation is expressed by its *p*-value, the probability of obtaining a deviation at least as large by chance if the model holds (see Methods for details). A TU fails the test when its *p*-value remains significant after correction for multiple testing, at a false-discovery rate of 5%. The *p*-values of the example *E. coli* TUs are given in the panels of Fig. 5; the TUs of the bottom row fail the test, which in this organism corresponds to *p* ≤ 0.0015. In total, 34 of the 1134 TUs fail in *E. coli* and 41 of the 968 in *S. aureus* [Fig. 6(a,b)].

**FIG. 5.**
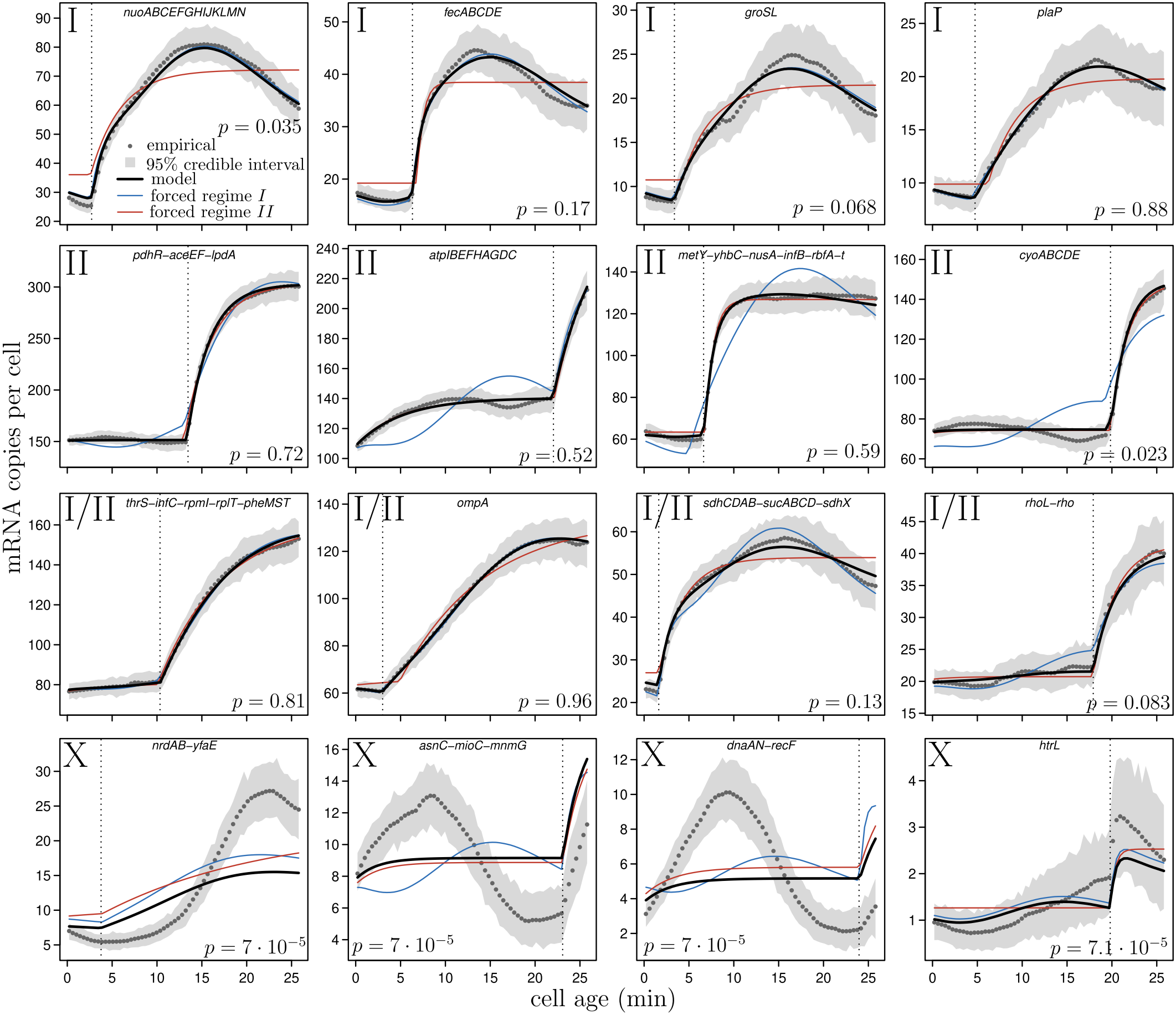
Examples of expression profiles of *E. coli* TUs. First row: regime I; second row: regime II; third row: TUs whose regime is not reproducible across the half-fits, marked as I/II; fourth row: TUs that fail the goodness-of-fit test, marked as X (Fig. 6). Within each row the TUs are the most highly expressed of their kind. Points and grey bands: empirical profiles with their 95% credible intervals, in mRNA copies per cell (Methods); thick black lines: model profiles; thin blue and red lines: best fits with the TU forced deep into regime I or II, respectively; dotted vertical lines: fitted replication time of the locus. The *p*-value of the goodness-of-fit test is given in each panel. With the Benjamini–Hochberg correction at a false-discovery rate of 5%, the fit fails when *p* ≤ 0.0015 (see Fig. 6).

**FIG. 6.**
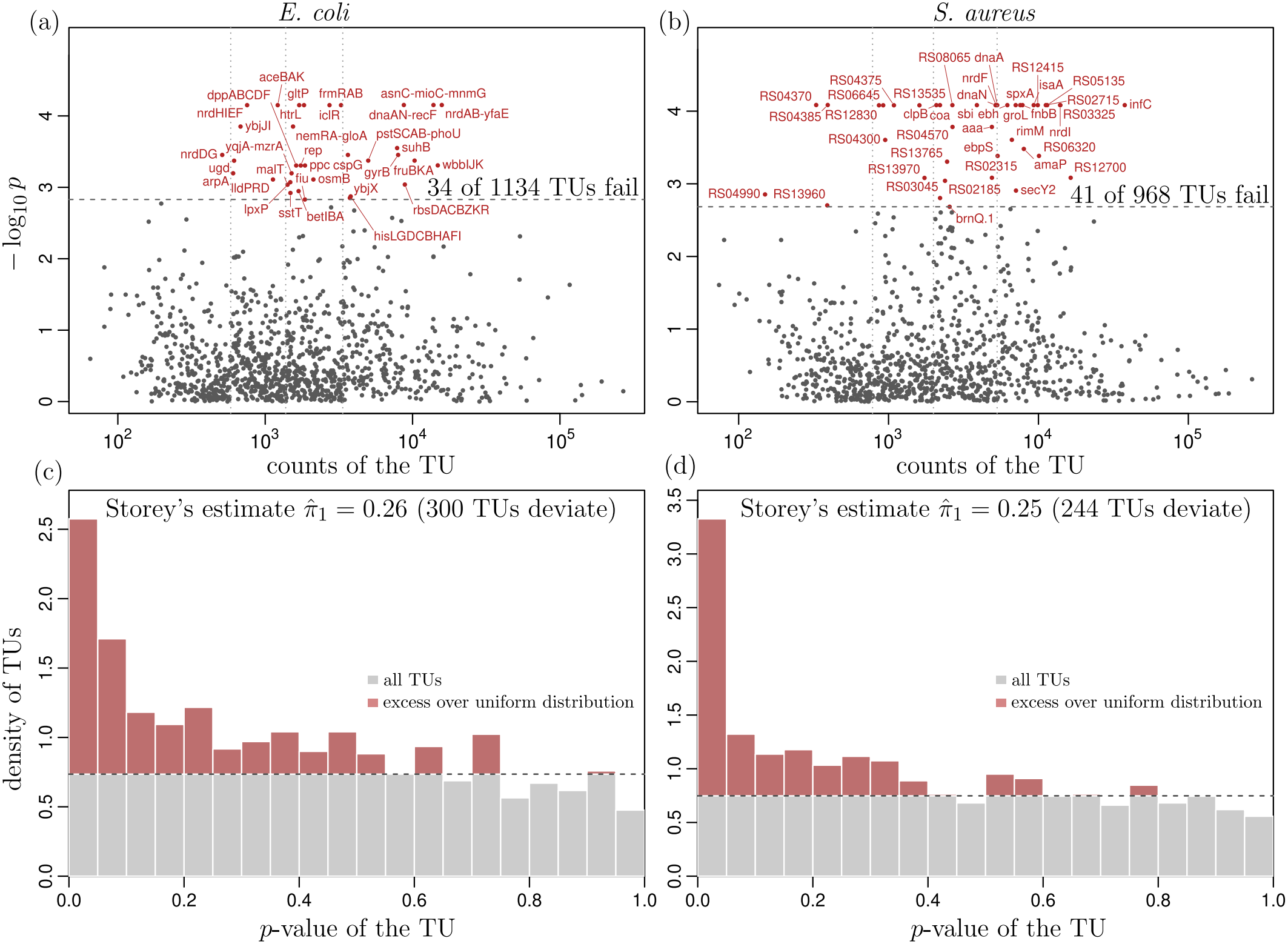
Goodness of fit of the model. (a,c) *E. coli*; (b,d) *S. aureus*. (a,b) Each point is one TU; the abscissa is its total number of counts over all cells and the ordinate the significance of its deviation from the model, obtained by comparing its fitted deviation amplitude with those of the synthetic replicates (Methods). Vertical dotted lines separate the four expression quartiles (Q1–Q4) within which the null distribution is pooled. The horizontal dashed line marks the Benjamini–Hochberg threshold at *q* = 0.05; the TUs above it fail the test and are shown in red and labeled. (c,d) Histogram of the *p*-values of all TUs. The dashed line marks the uniform distribution expected for the TUs that the model describes; the red part of the bars is the excess of small *p*-values over it, from which Storey’s estimate 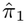 of the fraction of deviating TUs is obtained.

If the model described all TUs, their *p*-values would be uniformly distributed. The excess of small *p*-values over this expectation gives Storey’s estimate [69] of the total fraction of deviating TUs, including those whose deviations are too small to be flagged individually; it is about a quarter in each organism [Fig. 6(c,d)]. In the canonical model, with *R*_*f*_ held constant, 99 TUs fail in *E. coli* and 178 in *S. aureus*, and the estimated fractions of deviating TUs rise to 41% and 50%, respectively (Fig. S4), which again supports the need for a cell-cycle-dependent *R*_*f*_(*t*).

Interestingly, the largest deviations belong to TUs associated with DNA replication: in *E. coli*, the three ribonucleotide reductase operons *nrdHIEF, nrdDG* and *nrdAB-yfaE, dnaAN-recF*, and *asnC-mioC-mnmG*, whose *mioC* promoter lies next to *oriC* and carries DnaA boxes; in *S. aureus, dnaA, dnaN, nrdI* and *nrdF* (Fig. S5). A gene-set enrichment analysis over Gene Ontology terms [70, 71] of the TUs ranked by the significance of their deviation confirms this picture (Figs. S6 and S7; Methods): deoxyribonucleotide metabolism and DNA replication are the most enriched terms among the poorly fitted *E. coli* TUs, and DNA replication and deoxyribonucleotide biosynthesis among the *S. aureus* ones; no term remains significant after correction for the number of terms tested (842 Gene Ontology biological-process terms in *E. coli* and 440 in *S. aureus*). However, the recurrence of the same few TUs among the failures of both organisms suggests that they are actively regulated over the cell cycle. Two further groups stand out among the failures. The first consists of TUs for which a transient change of transcription triggered by the replication of the locus was proposed in Ref., among them *nemRA-gloA* and *aceBAK* in *E. coli* and the *gbaA*-regulated operon RS13960 in *S. aureus*; we return to them in Section III F. The second, in *S. aureus*, consists of TUs encoded on mobile genetic elements (RS04370, RS04375 and RS04385, which have the largest deviations of all), whose expression dynamics are probably unrelated to the replication cycle of the chromosome.

### E. TUs are divided roughly evenly between the two regimes

The regime of a TU is set by its saturation constant *K*_*g*_. We designate a TU as deep in regime I when its promoter occupancy follows *R*_*f*_(*t*) to within 15% (*K*_*g*_ ≥ 5, in units of the cell-cycle mean of *R*_*f*_), and as deep in regime II when its occupancy is within 15% of saturation (*K*_*g*_ ≤ 0.2). For many TUs the data do not determine the regime: fits to different random halves of the cells often disagree on it. We therefore assign a regime only to the TUs on which all fits to five random splits of the cells agree (Methods). This criterion is met by 304 *E. coli* TUs (83 deep in regime I, 218 deep in regime II, 3 intermediate) and 344 *S. aureus* TUs (106, 218 and 20). These are mostly highly expressed TUs: for weakly expressed ones the counts do not determine the regime, which limits what can be said about the regime of an individual TU (see Discussion). On synthetic datasets, in which the regime of every TU is known, 92% of the TUs assigned in this way carry their input regime, and fewer than 1% are assigned to the opposite regime (Methods).

To estimate the fractions of the two regimes among all TUs, we represent the average profile of the TUs without a reproducible regime as a mixture of the two reproducible profiles of Fig. 7; the resulting weights, combined with the counts of the reproducible sets, give a regime-I fraction of 39% in *E. coli* and 44% in *S. aureus*. In both organisms, then, the two regimes are of comparable size: neither regime can be neglected when modeling genome-wide cell-cycle expression.

**FIG. 7.**
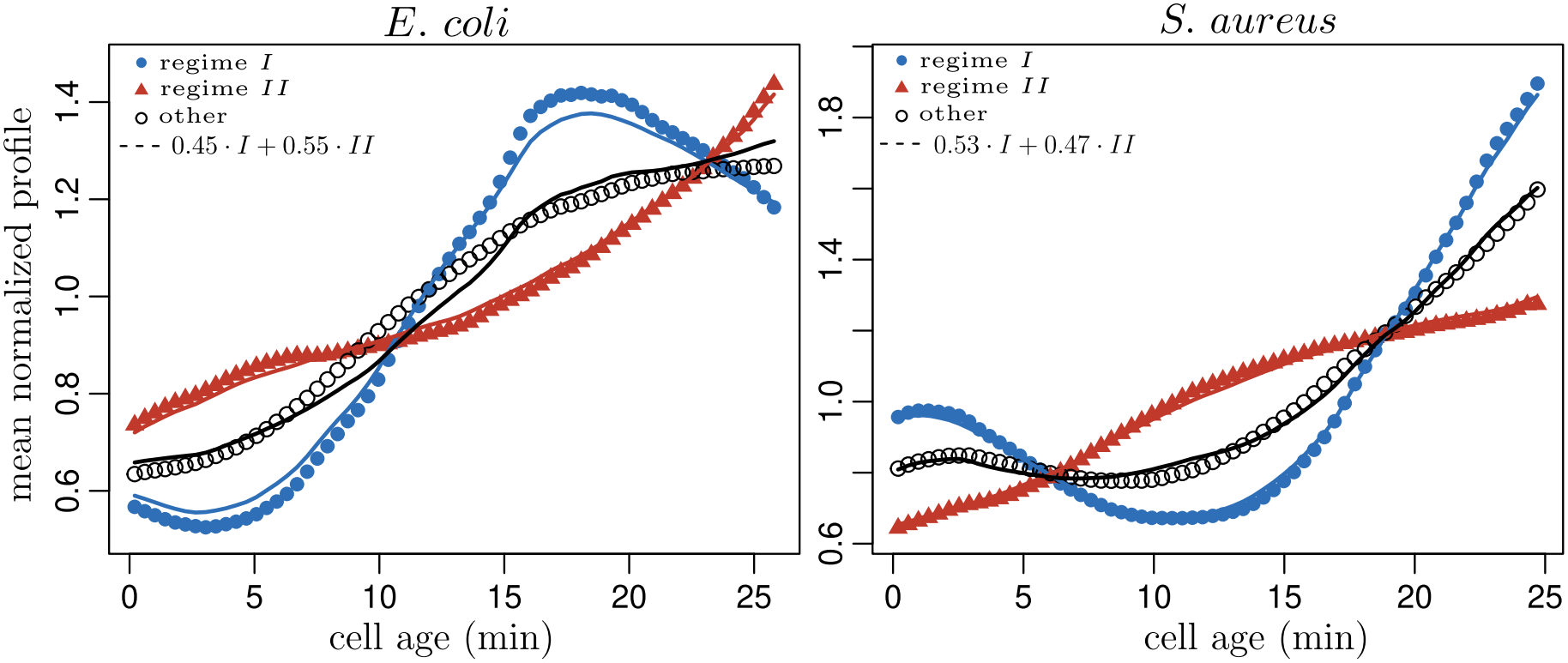
Average TU profiles by inferred transcriptional regime. The expression profile of each TU (the posterior-weighted average of the counts of all cells over the age, multiplied by *M(t)*; see Methods) was normalized to its cell-cycle mean, and the normalized profiles were averaged within each class (markers). The same procedure was applied to the model profiles (solid lines). The average profile of the remaining TUs was fitted as a linear combination of the two others (black line); the resulting weights are given in each panel.

The degradation rates *γ*_*g*_ are the least well determined of the TU-specific parameters, because each is inferred only from how fast the profile of its TU relaxes after a change in its transcription rate. On the synthetic replicates an individual fitted rate is uncertain by a factor of 1.7. Accordingly, over all TUs the fitted rates of *E. coli* correlate only weakly, although significantly, with the rates measured by transcription arrest (Spearman *ρ* = 0.15, *p* = 10^−6^; Fig. S8). The correlation is carried by the highly expressed TUs, whose rates are better determined: it is *ρ* = 0.46 (p = 2 × 10^-15^) in the upper quartile of expression and absent in the three lower quartiles (Supplementary Note 5). Their median, 0.5 min^-1^, is about half the measured one, 0.94 min^-1^, a difference within the several-fold spread of absolute rates between measurement methods (Supplementary Note 5).

Several *E. coli* promoters whose response to RNAP availability has been measured directly [28, 36] provide a consistency check: within the limits of a qualitative comparison, their regime assignments agree with the direct measurements (Supplementary Note 4 and Table S1).

### F. Replication-triggered transients can be detected only for a few TUs

Pountain *et al*. [8] attributed the departures of the expression profiles from the canonical, dosage-driven form to replication-triggered transients: a change of the transcription rate of a gene by some factor for some time after the replication of its locus (see Introduction). Our model contains no such transients and attributes the departures to *R*_f_ (*t*) instead. We therefore asked whether transients can be detected in the data once gene dosage and *R*_f_ (*t*) are accounted for. Adding a transient to every TU in the cross fits, with *R*_f_ (*t*) and the regimes held fixed, raises the marginal log-likelihood by 800 (*E. coli*) and 1300 (*S. aureus*). However, the same procedure applied to synthetic replicates of our model, which contain no transients, raises it by 500 in both organisms, because two additional free parameters per TU also fit the random deviations of the empirical profiles. The fitted transients are correspondingly unstable: the two halves of the cells agree on the sign of the transient for only 163 (*E. coli*) and 149 (*S. aureus*) TUs, against about 110 on the transient-free replicates. Most of the gain is thus overfitting: for most TUs the quality of the data does not allow a transient to be told apart from the random deviations of the empirical profile. This does not mean that transients are absent: the gain on the real data exceeds the gain on the transient-free replicates, and the two halves agree on the sign of the transient somewhat more often than on the replicates. In particular, the TUs for which replication-triggered changes of transcription were proposed in Ref. [8] (see also Ref. [14]), such as *nemRA-gloA* and *aceBAK* in *E. coli* and the *gbaA*-regulated operon RS13960 in *S. aureus*, for which the effect was shown to disappear on deletion of the repressor [8], are among the TUs that fail our goodness-of-fit test (Fig. 6). For each of these three TUs the two halves of the cells agree on a transient increase of the transcription rate after the replication of the locus, and with this transient the TU no longer fails the test. More generally, of the TUs that fail the test at this stage of the fit, 25 of 31 in *E. coli* and 32 of 48 in *S. aureus* no longer fail once the transient is included, and for 15 and 19 of them the two halves agree on its sign; the replication-associated TUs *nrdAB-yfaE, dnaAN-recF* and *dnaA*, and the TUs on mobile genetic elements, still fail. Our analysis is therefore consistent with the replication-triggered transients reported for individual genes [8, 14]; with the present data, however, a transient can be detected only where it is strong, which is the case for a small number of TUs. For the remaining TUs the quality of the data does not allow us to tell whether a transient is present, and we therefore do not include transients in the model.

## IV. DISCUSSION

Coarse-grained models of bacterial transcription have generally treated the transcriptome as operating in a single global regime: either all genes compete for a limiting pool of RNAP (regime I), or all promoters are RNAP-saturated, such that transcription is determined primarily by DNA template abundance rather than by R_f_ (regime II). For example, in Refs. [13, 22, 72] it was assumed that the initiation rate of every protein-coding gene is proportional to the available RNAP concentration, corresponding to the regime-I limit. Our results suggest that this global-regime approximation should be reconsidered. In both *E. coli* and *S. aureus*, the transcriptome appears to comprise a mixture of the two regimes, with neither restricted to a small minority of TUs. Thus, although gene dosage remains the dominant determinant of cell-cycle expression, RNAP competition introduces a smaller but systematic modulation of regime-I TUs.

Our results further suggest that modulation of the available RNAP concentration buffers rRNA production against deviations from homeostatic growth. The model also predicts that total mRNA abundance (excluding mRNA of ribosomal proteins) does not grow in proportion to the cell volume, so that its concentration varies over the cell cycle. Direct measurements of total mRNA abundance, as well as free RNAP concentration, across the cell cycle would therefore provide an important experimental test of this prediction.

The coexistence of regime-I and regime-II TUs implies that any change in the available RNAP concentration, whatever its origin, affects the transcriptome non-uniformly: regime-I TUs respond, whereas regime-II TUs are buffered. Within the cell cycle, such a change arises from replication of the *rrn* operons. Beyond the cell cycle, several mechanisms by which bacteria respond to environmental changes, including the stringent response [73] and Rsd-mediated sigma-factor regulation [74], likewise alter the availability or allocation of RNAP, and should therefore also act differentially on the two classes of TUs. Whether this differential sensitivity is exploited as a regulatory mechanism, or merely represents an unavoidable by-product of RNAP allocation, remains an open question.

A natural next question is what determines the transcriptional regime of a TU and whether regime assignment correlates with gene function, promoter architecture, chromosomal position, or other genomic properties. Our current analysis does not allow this question to be answered reliably. Regime assignments can be trusted primarily for highly expressed TUs, whose lower measurement noise provides sufficient statistical power to distinguish between regimes I and II. Any enrichment analysis based on this restricted subset would therefore be strongly confounded by expression level.

The TUs that fail the goodness-of-fit test do not suffer from the expression-level confound, because each is compared with replicates of the same expression level. Among them, in both organisms, are TUs of DNA replication and nucleotide synthesis, which suggests that their transcription is regulated over the cell cycle beyond the effects of gene dosage and RNAP availability. Among them are also TUs with a replication-triggered transient change of transcription [8, 14] (Section III F) and, in *S. aureus*, TUs on mobile genetic elements. This list is not necessarily complete: some regulatory effects may remain undetectable because of measurement noise, and the flexibility of the model may allow some regulation to be absorbed into the fitted parameters. Additional biological replicates would make the identification of such TUs more reliable.

In sum, our approach sorts the TUs of a transcriptome into three groups: those whose cell-cycle expression follows gene dosage and the available RNAP concentration (regime I), those that follow gene dosage alone (regime II), and the few that are additionally regulated over the cell cycle. The underlying question, whether the transcription rate of a gene is set by the number of its copies alone or also by the concentration of available polymerases, is not specific to bacteria. In eukaryotes, mRNA synthesis increases with cell size, which has been attributed to a limiting amount of RNA polymerase II [18, 19, 72], and individual genes respond differently when the level of RNA polymerase II is perturbed in mammalian cells [37], which suggests that eukaryotic promoters, too, operate in different regimes. The approach can be extended to eukaryotes, because its principle is general: a concentration of available polymerase that is shared by all genes and varies over the cell cycle can be inferred from single-cell transcriptomes, together with the sensitivity of each gene to it. Three features of the present model are specific to bacteria and would have to be modified. First, eukaryotic chromosomes are replicated from many origins during S phase, so that the replication time of a gene would be taken from a replication-timing program instead of the Cooper–Helmstetter model. Second, the doubling of gene dosage is in part buffered [9], so that the transcription rate could no longer be assumed proportional to the gene copy number. Third, a much larger part of the transcriptome is under dedicated cell-cycle regulation, which would have to be modeled explicitly. With these modifications, the model could establish, gene by gene, how the competition for a shared transcription machinery shapes gene expression across the cell cycle.

## V. METHODS

### A. Data

We use the scRNA-seq count matrices of Ref. [8]: 57,417 *E. coli* and 49,307 *S. aureus* cells for which the authors inferred a cell-cycle angle. The count matrices and the raw sequencing reads are deposited in the Gene Expression Omnibus under accession GSE217715; we used the count matrices and cell-cycle angles of the repository accompanying that work, https://github.com/yanailab/TRIPs. Genes are combined into TUs as described below, the counts of the genes of a TU are summed, and the ribosomal-protein TUs are removed (see below), leaving 1134 *E. coli* and 968 *S. aureus* TUs. Cells with fewer than 20 counts in these TUs are discarded, leaving 56,315 and 48,817 cells, with a median of 148 and 155 counts per cell. The cell-cycle duration is *τ* = 26 min for *E. coli* and *τ* = 24.9 min for *S. aureus*.

### B. Inference of transcriptional units

For *E. coli*, TU membership was taken from the `RegulonDB` transcription-unit annotation [45], with unannotated genes retained as single-gene TUs. For *S. aureus*, TUs were inferred *de novo* from the genome annotation, following the main criterion used by operon predictors such as `DOOR` [75] and `Operon-mapper` [76], namely the intergenic distance: consecutive genes on the same strand separated by less than 50 bp (shorter than a typical promoter, so that such a gap is unlikely to contain one) were assigned to the same TU. These operationally defined TUs do not necessarily coincide exactly with biological operons. Each *S. aureus* TU was named after its first transcribed gene.

### C. Selection of the TUs

After removing the *rrn* and ribosomal-protein genes and combining genes into TUs, the raw *E. coli* dataset comprises 2603 TUs and the *S. aureus* dataset 1687 TUs. Weakly expressed TUs and TUs whose profiles are dominated by high-frequency noise were removed on the basis of the binned expression profiles of Ref. [8]. A TU was excluded if its length-normalized counts fell below 5 in any time bin, where the length-normalized counts are the counts summed over the genes of the TU, divided by the total length of these genes and multiplied by the mean TU length so as to remain on the scale of counts; this normalization puts TUs of different lengths on a common scale, since a long operon collects more reads than a short gene at the same copy number. Of the remaining TUs, we retained only those whose profile varies over the cell cycle by more than its noise. For each TU, the binned profile was divided by its mean over the bins. The noise variance of the profile was estimated from the differences between successive bins [77], which for a profile that changes smoothly over the cell cycle reflect the noise and not the cell-cycle variation itself. The signal is what remains of the total variance of the profile after subtracting the noise variance, and a TU was retained when the signal-to-noise ratio exceeded 2. This leaves 1151 *E. coli* and 985 *S. aureus* TUs. The ribosomal-protein TUs among them (17 in each organism, defined as the TUs containing a gene named *rpl, rps* or *rpm*) are excluded from the fit: they are so abundant that they would dominate the fit. In *E. coli*, for example, the four large ribosomal-protein operons alone hold a third of all counts.

### D. Initialization of the cell ages

The cell-cycle angle *θ* of each cell inferred in Ref. [8] (scVI denoising [78], UMAP embedding [79], angle in the UMAP plane) is used only to initialize the inference described below: the inference does not start from a single age per cell but from a weight distribution over the grid of ages (see Cell ages as latent variables below), a von Mises kernel centered on the age that corresponds to the angle of the cell, with concentration *κ* = 8 (standard deviation 21°). This kernel takes the place of the posterior in the first E-step of every EM run, the null fit and each fit of *R*_*f*_ (*t*) alike, and that is the only point at which the angles enter; from the second iteration on, the age distribution of every cell is the one implied by its counts. The initialization nevertheless matters for one quantity: the inferred ages stay close to their initial values, so that the offset *θ*_0_ defined below sets the position of the division along the inferred cycle and, with it, the fitted *D* (Supplementary Note 2). The angle determines the pseudo-age only up to an additive constant: the pseudo-age, which is zero at cell birth and 2*π* at division, is *ϕ* = (*θ* + *θ*_0_) mod 2*π*. The offset *θ*_0_ is estimated from the raw counts. The coefficient of variation of the logarithm of the total number of counts per cell is computed in a running window of ±40° along *θ* and smoothed with a Savitzky–Golay filter of width 14.6°. The angle at which it is largest is taken as the division, because the window there holds both the smallest cells (just after birth) and the largest (just before division). This recovers *θ*_0_ to within ∼5° where it is known (Fig. S9). To convert a pseudo-age to a cell age, we assume an exponentially growing steady-state population with a fixed cell-cycle duration *τ*, in which the age is distributed as [63] 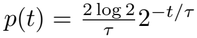, and that the pseudo-age is uniformly distributed over the cells, which follows from the way in which UMAP constructs its embedding (cells lying along a closed curve are placed at equal spacing along the ring that they form). Equating the fraction of cells younger than a cell of pseudo-age *ϕ, ϕ/*2*π*, to the cumulative age distribution gives

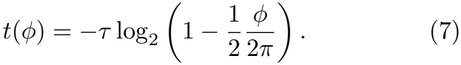

### E. Using the Cooper–Helmstetter model to determine the TU replication times

If the locus corresponding to TU *g* is replicated at time *t*_*g*_, its dosage doubles, such that *d*_*g*_(*t > t*_*g*_) = 2*d*_*g*_(*t < t*_*g*_). We determine *t*_*g*_ using the Cooper–Helmstetter model of cell-cycle progression [61], based on the replication period *C*, the time *D* between termination and division, both fitted as global parameters, and the chromosomal position of TU *g* relative to the origin of replication. For a circular chromosome of length *L*, let *ℓ*_*g*_ denote the shortest chromosomal distance between TU *g* and the origin. Its replication time is then 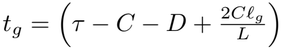 mod *τ* . In the fit, the replication time of each TU is allowed to deviate from this prediction by at most 3 min (2.3 min in *S. aureus*). The fitted replication times are shown as dashed curves in Figs. 3 and S1.

### F. Likelihood of the counts of a cell

Let *y*_*cg*_ be the number of counts of TU *g* in cell *c* and *N*_*c*_ = Σ_*g*_ *y*_*cg*_ its total. If the molecules of a cell are captured independently with a cell-specific efficiency, the counts of a cell of age *t* are, conditionally on *N*_*c*_, multinomial with probabilities equal to the mRNA fractions *ψ*_*g*_(*t*) = *m*_*g*_(*t*)*/M* (*t*), where *M* (*t*) = Σ_*g*_ *m*_*g*_(*t*); the capture efficiency, which varies strongly from cell to cell, drops out. To allow for biological and technical variation of the fractions between cells of the same age, we use the Dirichlet-multinomial distribution,

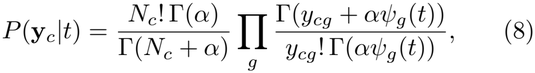

which reduces to the multinomial as *α* → ∞. Under the multinomial, all cells of age *t* have exactly the fractions *ψ*_*g*_(*t*) and differ only through the sampling of their *N*_*c*_ molecules. In the Dirichlet-multinomial the fractions of each cell are themselves drawn around *ψ*_*g*_(*t*), with a spread set by *α*, so that the variance of a count is inflated by the factor (*N*_*c*_ + *α*)*/*(1 + *α*) and the information carried by a cell saturates once *N*_*c*_ grows beyond *α* instead of increasing without bound. Two things follow for the inference. A cell with an unusually large count of one TU, from a transcriptional burst or a technical artifact, is not assigned a sharp age on the strength of that count alone, because the model can attribute the excess to the cell rather than to its age; and the most deeply sequenced cells do not dominate the fit. The concentration *α* was chosen on a grid (∞, 10^5^, 3 × 10^4^, 10^4^, 5 × 10^3^, 3 × 10^3^, 2 × 10^3^, 10^3^, 500) by evaluating, for each value, the marginal likelihood of the data at the parameters of the fit with constant *R*_*f*_ ; the maximum is at *α* = 10^4^ for *E. coli* and 3 × 10^3^ for *S. aureus*, 6 × 10^3^ and 2.5 × 10^4^ log-units above the multinomial. The overdispersion is mild at the sparsity of these data (a variance inflation of a few percent for a typical cell), but the data decisively reject the multinomial.

### G. Cell ages as latent variables

The age of a cell is not observed. Its prior distribution is the steady-state age distribution, *p*(*t*) ∝ 2^*−t/τ*^, discretized on a grid of 64 ages *t*_*a*_ equally spaced over the cycle; it is the same for every cell. The likelihood of the counts of a cell is the marginal over its age,

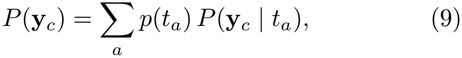

the prior-weighted sum of Eq. (8) over the grid, and the likelihood of the data is the product of Eq. (9) over the cells. With the ages integrated out, this marginal likelihood is a function of the model parameters alone (levels, *γ*_*g*_, *t*_*g*_, *K*_*g*_, the knots of *R*_*f*_, the deviations, *C* and *D*), and it is the quantity that the fit maximizes (up to the penalties described below), that is monitored for convergence and that all model comparisons are based on.

The maximization uses the expectation–maximization (EM) algorithm (Supplementary Note 6), which alternates two steps (Fig. S10, top). In the E-step, the posterior distribution of the age of every cell over the grid is computed from the current parameters, *w*_*ca*_ = *p*(*t*_*a*_)*P* (y_*c*_|*t*_*a*_)*/P* (y_*c*_); the normalizing constant of this posterior is Eq. (9), so that the marginal likelihood is obtained in the same step at no extra cost. In the M-step, the posteriors are held fixed and the parameters are updated to maximize the expected complete-data log-likelihood, *Q* = Σ _*c*_ Σ_*a*_ *w*_*ca*_ log *P* (y_*c*_|*t*_*a*_), taken in its multinomial form, which depends on the data only through the posterior-weighted counts *S*_*ga*_ = Σ_*c*_ *w*_*ca*_*y*_*cg*_, the expected number of counts of TU *g* at age *t*_*a*_. The Dirichlet-multinomial thus acts in the E-step and in the marginal likelihood, where it sets how sharply the counts of a cell determine its age and how much each cell weighs, while the M-step matches the model fractions to the posterior-weighted counts; since the Dirichlet-multinomial has the same mean as the multinomial, this update targets the same fractions and the overdispersion introduces no bias in them. The posterior-weighted averages *S*_*ga*_*/* Σ_*g*_ *S*_*ga*_ are also the empirical mRNA-fraction profiles shown in Figs. 3–7.

Treating the ages as point estimates would not be innocuous. The age of a cell is estimated from the same counts that are then averaged into the profile at that age, so that the noise of the counts is correlated with the error of the age; the reconstructed profiles then acquire a cell-cycle structure of their own. We tested this on three synthetic *S. aureus* populations generated with a constant *R*_*f*_ : a fit to the profiles reconstructed from point-estimate ages returned a non-constant *R*_*f*_ (*t*) in all three, with an amplitude (the standard deviation of log *R*_*f*_ over the cycle) of 0.16–0.18, larger than the 0.135 of the curve predicted by Eq. (6), whereas the latent-age inference returns an amplitude of 0.010 (Supplementary Note 3).

### H. Model profiles and their parameters

The model profile of TU *g* at age *t* is Eq. (3) with the TU-specific parameters *f*_*g*_Γ_*g*_, *γ*_*g*_, *K*_*g*_ and *t*_*g*_ and the shared *R*_*f*_ (*t*); the fractions determine the prefactors *f*_*g*_Γ_*g*_ only up to a common scale, which is left arbitrary. A few TUs are not described by this model at all, for instance the *nrdAB* and *dnaAN* TUs. Fitted with the bare model, such outliers would cost a very large likelihood penalty, and the fit would reduce it by distorting the parameters they share with all other TUs, above all the curve *R*_*f*_ (*t*), and with it the regimes. To prevent this, every TU is allowed a smooth multiplicative deviation from its model profile, exp[*δ*_*g*_(*t*)], where *δ*_*g*_(*t*) is a linear combination, with four coefficients per TU, of cos(*ϕ/*2), sin(*ϕ/*2), cos *ϕ* and sin *ϕ* in the phase *ϕ* of Eq. (7): the first harmonic of the cycle and two functions with a period of two cycles, so that the basis also contains a monotone trend and a single hump, and the deviation need not take the same value at birth and at division; the coefficients are bounded to ±1.5. The deviation is penalized by a heavy-tailed penalty, 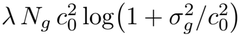, where *σ*_*g*_ is the standard deviation of *δ*_*g*_(*t*) over the cycle, *N*_*g*_ the total number of counts of the TU, *λ* = 1 and *c*_0_ = 0.1. For small deviations this penalty is quadratic and shrinks them to zero, so that the profile of an ordinary TU is the bare model; for large ones it saturates, so that an outlier is fitted by its own deviation instead of pulling the shared parameters.

*R*_*f*_ (*t*) is represented by log *R*_*f*_ at 15 points (knots) equally spaced in the phase *ϕ*, with linear interpolation between them, periodicity enforced, and the mean of the knots fixed to zero (the scale of *R*_*f*_ is absorbed into *K*_*g*_). The knots are subject to a roughness penalty, 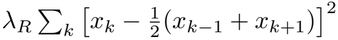 with periodic indices, *λ*_*R*_ = 5 × 10^4^ for *E. coli* and 5000 for *S. aureus*. Without it, the fitted curve on the real data alternates from knot to knot and runs to the bounds of the knots. The roughness penalty was chosen to reproduce the known *R*_*f*_ (*t*) inputs in simulated datasets, including the null model *R*_*f*_ = 1 input.

### I. Maximization

The M-step is a conditional maximization, in which the groups of parameters are updated in turn. The prefactors *f*_*g*_Γ_*g*_ are updated in closed form (a fixed-point iteration, 8 steps). The parameters *γ*_*g*_, *t*_*g*_ and *K*_*g*_ are chosen on grids (25 values of *γ*_*g*_ between 0.05 and 2 min^*−*1^, *t*_*g*_ within ±3 min of its Cooper–Helmstetter value, 9 values of *K*_*g*_ between 10^*−*3^ and 10^3^) and then refined locally. The knots of *R*_*f*_ are updated by bounded quasi-Newton optimization (L-BFGS-B, at most 40 iterations per pass, knots within ±1.5), and the deviation coefficients by 4 Newton steps with iteratively reweighted penalties. Finally, *C* and *D* are updated by a grid search around their current values (steps of 0.25–2 min), after the per-TU replication shifts have been re-centered. Three such passes are made per EM iteration. The grid values in minutes are those of *E. coli* ; the *S. aureus* fits were run with a nominal cell-cycle duration of 32 min and, since the model depends on time only through *t/τ*, all times and rates were rescaled to the measured *τ* = 24.9 min, so that for *S. aureus* the grids are 0.064–2.6 min^*−*1^ for *γ*_*g*_, ±2.3 min for *t*_*g*_, and steps of 0.2–1.6 min for *C* and *D*. The EM is run for at most 30 iterations and stopped earlier once the marginal likelihood improves by less than two log-units from one iteration to the next; on the real data the fits run to the limit, where the improvement per iteration is of the order of one log-unit. The fit with constant *R*_*f*_ (the null model) is obtained by the same algorithm with *R*_*f*_ ≡ 1, for at most 20 iterations, from the initial state *γ*_*g*_ = 0.3 min^*−*1^ (0.39 min^*−*1^ in *S. aureus*), *t*_*g*_ at its Cooper–Helmstetter value, *f*_*g*_Γ_*g*_ equal to the mean count of the TU, deviations zero, and *C* and *D* at the values of a preliminary fit of the same model to the binned profiles of Ref. [8] (*C* = 49.1, *D* = 10.6 min for *E. coli* ; *C* = 33.8, *D* = 1.1 min for *S. aureus*). Each fit of *R*_*f*_ (*t*) starts from the same initial state as the null fit, with its starting curve of *R*_*f*_ (*t*) (see Starting points) and every TU placed deep in regime II (*K*_*g*_ = 10^*−*3^), so that the regimes are assigned by the fit and not inherited from the start; it is run for 5 iterations from the starting curve and then for at most 30 further iterations under the stopping rule above. The null fit is not used as a starting point of the fits of *R*_*f*_ (*t*).

The null fit serves two purposes. It is the reference against which the results are measured: the likelihood gain of a varying *R*_*f*_ (*t*) over a constant one, quoted for the real data and used in the negative controls, is the marginal likelihood of the full fit minus that of the null fit on the same cells. Furthermore, it sets the overdispersion *α*, so that this choice is not confounded with the shape of *R*_*f*_ (*t*). Since the fits of *R*_*f*_ (*t*) start from the angle kernel themselves, omitting the null fit would change nothing in them; the baseline would simply be missing.

### J. Cell-split estimation of *R*_*f*_ (*t*)

The per-TU regime, *K*_*g*_, and the shared curve, *R*_*f*_ (*t*), are not estimated from the same cells. On synthetic cells generated with a constant *R*_*f*_, a fit in which both are free returns a reproducible non-constant curve, with an amplitude (the standard deviation of log *R*_*f*_ over the cycle) of 0.07–0.10 in *E. coli* and 0.09–0.17 in *S. aureus*, depending on the starting curve, against 0.007 and 0.010 with the cell split (Supplementary Note 3): each TU takes the value of *K*_*g*_ that best fits the random deviations of its empirical profile, and the shared curve settles on the shape that gains most from this selection, which depends only on the replication times and levels of the TUs and not on the data. To avoid this, the cells are divided at random into two halves. The full model is fitted to each half; the values of *K*_*g*_ obtained on one half are then fixed, and everything else—*R*_*f*_ (*t*), *γ*_*g*_, *t*_*g*_, the levels, the deviations, *C* and *D*—is re-estimated on the other half. Like the free fits, this cross fit is run from three starting curves of *R*_*f*_ (*t*), and one of the three resulting fits is selected (see Starting points below). The split thus enters at the level of whole EM runs and not within an iteration: on each half, three EM runs are made in sequence—the null fit, the free fit (three starts, one selected) that provides the regimes, and the cross fit with the regimes of the other half—and the E-step of a run on one half involves only the cells of that half (Fig. S10, bottom). The two curves obtained in this way, each from cells that played no part in the choice of the regimes it was fitted with, are averaged; their agreement (correlation 0.9991 in *E. coli* and 0.9985 in *S. aureus*) is a check of the reproducibility of the curve. All per-TU quantities are taken from the same fits of the halves: the regimes *K*_*g*_ from the two free fits, and *γ*_*g*_ (geometric mean), *t*_*g*_, the levels, the deviations, *C* and *D* as the average of the two cross fits, each of which is a fit to half the cells with the regimes of the other half. The empirical profiles of Figs. 3–5 are the posterior-weighted counts of all cells, the cells of each half weighted by the age posteriors of the cross fit of that half, and the model profiles are the average of the two cross-fit models. The averaging over the age posteriors is what makes the empirical profiles smooth. The credible bands of Figs. 5 and S5 show the uncertainty behind them: in each of 200 draws the age of every cell is drawn from its posterior and the cells are resampled with replacement, the counts are binned on the age grid and the binned profile is normalized to its mean; the band is the 2.5–97.5% range of the draws at each age node.

### K. Starting points

The likelihood of the real data has several local maxima that differ in which TUs are assigned to regime I: besides the maximum of the *rrn*-like kind, one whose *R*_*f*_ (*t*) is close to the mirror image of it and, in *E. coli*, one whose *R*_*f*_ (*t*) is shifted by about a quarter of the cycle. The expectation–maximization iteration converges to one or another depending on its starting curve, and a choice among briefly iterated starts does not separate them, because the regimes re-adapt only slowly. Every fit of *R*_*f*_ (*t*) is therefore run to convergence from three starting curves, a constant, the prediction of Eq. (6) evaluated with the *C* and *D* of the preliminary fit and projected onto the knots, and its mirror image (log *R*_*f*_*→*− log *R*_*f*_ ), and the fit with the largest marginal log-likelihood minus the per-TU deviation penalty is kept. Comparing the marginal likelihoods alone would ignore the price that a fit pays in per-TU deviations, which differs between the maxima (in *S. aureus* the mirror-image maximum has the larger likelihood on one half of the cells but pays for it with larger deviations). This approach was checked on the synthetic cells of Supplementary Note 3 (positive controls, negative controls and populations) simulated from the fitted model of each organism, where it selects the maximum corresponding to the input in every case; in the negative controls the choice is immaterial, since every maximum gives a flat curve after the cross step. The maximum of the *rrn*-like kind is selected on both halves in both organisms.

### L. Classification into regimes I/II

The regime of a TU follows from its fitted *K*_*g*_, in units of the cell-cycle mean of *R*_*f*_ : deep in regime I if *K*_*g*_ ≥ 5 (promoter occupancy proportional to *R*_*f*_ (*t*) to within 15%), deep in regime II if *K*_*g*_ ≤ 0.2 (occupancy within 15% of saturation), intermediate otherwise. An individual assignment is called reproducible when all ten half-fits of the five random splits of the cells agree on it. A single assignment is noisy: the two halves of a split agree on the regime of only 56% of the *E. coli* TUs and 61% of the *S. aureus* TUs, close to the agreement found in synthetic datasets generated from the model (58% and 64%). The accuracy of the criterion was estimated by applying the same five splits to the synthetic datasets, in which the regime of every TU is known. A similar number of TUs is assigned (321 and 355 on average), and 92% of them carry their input regime in both organisms: about 97% of the TUs assigned to regime II and about 85% of those assigned to regime I. Nearly all errors are TUs with an intermediate *K*_*g*_ assigned to one of the deep regimes, mostly to regime I; fewer than 1% of the assignments confuse the two regimes. The average profiles of Fig. 7 are those of the reproducible sets, with the TUs that fail the goodness-of-fit test (see below) removed from all three sets. The fraction of regime-I Tus estimated from them is obtained as follows: the average profile of the unassigned TUs is fitted as a non-negative linear combination of the two reference profiles, and the weight of the regime-I profile, together with the sizes of the three sets, gives the fraction.

### M. Fitted degradation rates

The fitted degradation rates of *E. coli* were compared with those measured by transcription arrest in Ref. [22], taken as the median over the genes of the TU (1004 TUs with a measurement). The uncertainty of a fitted rate was estimated from the synthetic replicates (Supplementary Note 3) as the standard deviation of log_10_ *γ*_*g*_ over the replicates; the geometric mean of the two cross fits is reported, so that a TU counts as being at a bound of the search interval only when both halves put it there (7% of the TUs).

### N. Synthetic cells

To test the inference, populations of cells were drawn from the model: 57,417 (*E. coli* ) and 49,307 (*S. aureus*) cells with ages drawn from *p*(*t*) ∝ 2^*−t/τ*^ on [0, *τ* ). The counts of a cell were drawn from the Dirichlet-multinomial distribution of the model fractions at its age, with the fitted *α* of the organism and the total of a real cell, so that the number of cells, the counts per cell, the expression levels of the TUs and the overdispersion are those of the real data. Each synthetic cell was given an angle equal to its true pseudo-age plus a Gaussian error with a standard deviation of 60°, the order of the error of the angles of Ref. [8]; *θ*_0_ and the time direction are taken as known for synthetic cells, so that the estimation of *θ*_0_ is tested separately (Fig. S9). Three sets of populations were generated in this way. The first consists of 50 replicate populations per organism, drawn from a free fit to all cells; they are used to estimate the statistical errors of the inferred quantities (Figs. 4 and S11), the null distribution of the goodness-of-fit test and the uncertainty of the degradation rates (Fig. S8). The second set of 50 populations per organism was drawn in the same way from the null fit to all cells, with a constant *R*_*f*_ ; it provides the null distribution of the likelihood gain of a varying *R*_*f*_ (Methods, Evidence for a non-constant *R*_*f*_ (*t*)) and the goodness-of-fit reference of the null model (Fig. S4). The third set consists of the controls of Supplementary Note 3: populations with the TU parameters (*γ*_*g*_, *K*_*g*_, *t*_*g*_ and levels), *C* and *D* of the preliminary fit (see Maximization), and with *R*_*f*_ (*t*) set either to a constant (negative control) or to the prediction of Eq. (6) (positive control). Each control population was passed through the same inference as the real data, with the same settings, exclusions, starting points and cell-split. The synthetic populations also show how precisely the age of a single cell is determined: in the fits to the first set, the most probable pseudo-age of a cell differs from its true pseudo-age by 30° (*E. coli* ) and 24° (*S. aureus*) in the median, with standard deviations of 60° and 51°.

### O. Goodness of fit

For each TU we ask whether its deviation from the model is larger than expected if the model were true. The deviation amplitude *σ*_*g*_ is the standard deviation of *δ*_*g*_(*t*) over the cycle (see Model profiles), averaged over the two cross fits. We compute it on the real data and, in the same way, on each of the 50 synthetic replicates. The replicates are generated from the model itself, so the deviations fitted on them come only from the noise and from the imperfections of the inference. Since the amplitude that a TU can take depends on its expression level, the null distribution is pooled within expression quartiles: the *p*-value of a TU is the fraction of the replicate amplitudes of the TUs of its quartile that reach its own value, with a pseudo-count of one. The Benjamini–Hochberg procedure [80] at *q* = 0.05 over the TUs of the organism gives the failing TUs (Fig. 6). Storey’s estimate [69] of the total fraction of deviating TUs, from the excess of small *p*-values over the flat distribution expected under the null, is 26% in *E. coli* (about 300 TUs) and 25% in *S. aureus* (about 240 TUs): beyond the failures that can be flagged individually, a quarter of the TUs carry deviations larger than the inference produces on exact realizations of the model, mostly small ones (Fig. 6).

### P. Enrichment of the failed TUs

Gene Ontology annotations of the *E. coli* K-12 proteome [81] (UniProt reference proteome UP000000625) and of the *S. aureus* USA300 proteome (UP000001939) were propagated up the ontology, so that a term includes the genes annotated to any of its descendants. A TU belongs to a term if any of its genes does; the background is the set of tested TUs. For the gene-set enrichment analysis [82], the tested TUs were ranked by − log_10_ of their goodness-of-fit *p*-value, and each biological-process term with 5 to 300 tested TUs (842 terms in *E. coli*, 440 in *S. aureus*) was scored by the enrichment of its members at the top of the ranking, with the normalized enrichment score and *p*-value computed by `fgsea` [83] from 10^4^ permutations; the *q*-values were obtained by the Benjamini–Hochberg procedure over the terms.

### Q. Replication-triggered transients

The transient of Refs. [8, 13] multiplies the transcription rate of TU *g* by 1 + *a*_*g*_ for a time *b*_*g*_ after the replication of its locus; if the window crosses division, its remainder acts in the daughters at half weight, the replicated copies being split between them. The profile with the transient has the same closed form as Eq. (3) with the transient factor inside the integrals. To test it, *a*_*g*_ was chosen on the grid {−0.9, −0.75, −0.5, −0.25, 0, 0.5, 1, 2} and *b*_*g*_ on {0.1, 0.2, 0.33, 0.45} *τ* in an additional EM stage on each half of the cells, started from the converged cross fit of that half, with *R*_*f*_ (*t*) held at the cross-fit curve and *K*_*g*_ at the regimes of the other half and everything else (*γ*_*g*_, *t*_*g*_, levels, deviations, *C, D*) re-estimated; the same stage without the transient is the baseline. The likelihood gain is attributed to TUs through the expected complete-data log-likelihood of each fit, summed over the halves, and the deviation amplitudes with the transient are tested against the replicate null as in Goodness of fit (which is slightly conservative, the replicates having been fitted without transients). The same two stages were run on two synthetic replicates per organism, which contain no transient, to calibrate the gain that the transient obtains from noise alone.

### R. Evidence for a non-constant *R*_*f*_ (*t*)

The null model keeps *R*_*f*_ = 1 and fits everything else; the cross fit of the full model adds the curve, 15 knots of log *R*_*f*_ with fixed mean, that is, 14 parameters. On the same cells the curve raises the marginal log-likelihood by 373 and 416 on the two halves of *E. coli* and by 970 and 958 on those of *S. aureus*, against a Bayesian information criterion penalty of 14 ln(number of cells) ≈ 140 per half. To see what a constant *R*_*f*_ would give, 50 populations per organism were simulated from the null fit (constant *R*_*f*_, no deviations, the cell numbers and counts of the real data) and passed through the same two fits. On them the gain never exceeds 16 log-units, and the amplitude of the fitted curve, sd(log *R*_*f*_ ), never exceeds 0.033 (*E. coli* ) and 0.046 (*S. aureus*), against 0.134 and 0.231 on the real data. The real values lie outside the range of all 50 null values (*p* = 1*/*51).

### S. Absolute mRNA numbers

The fractions *ψ*_*g*_(*t*) and the relative total *M* (*t*)*/M* (0) determine the mRNA numbers up to one factor. For Fig. S5 it is set with the smFISH measurements of Ref. [8] of six *E. coli* genes (*nrdA, dnaA, rho, cspA, metN* and *nemA*), available in two datasets. The cells with lengths in [*L*_*b*_, 2*L*_*b*_], with *L*_*b*_ = 3.32 *µ*m chosen to maximize their number, are assigned an age by *L*(*t*) = *L*_*b*_2^*t/τ*^, and their mRNA numbers are averaged in 12 age bins. For each gene and each dataset we take the ratio between the cycle-averaged number inferred from the scRNA-seq data and that measured by smFISH; the factor is chosen such that the geometric mean of these ratios is one. This gives *M* (0) = 2.8 × 10^3^ and a cycle average of 4.1 × 10^3^ mRNA molecules per cell; averaged over the exponential steady-state age distribution of the population [63], in which newborn cells are twice as frequent as dividing ones, the mean is 4.0 *×* 10^3^.

### T. Software

The inference was implemented in R (versions 4.6.1 and 4.6.2), with the model profiles and the Dirichlet-multinomial E-step written in C++ and called through `Rcpp` (version 1.1.1); sparse count matrices were handled with the `Matrix` package (version 1.7-5), and the enrichment analysis used `fgsea` (version 1.38.0).

## ACKNOWLEDGMENTS

M.S. and A.A. were supported by the European Union (ERC, BIGR, 101125981) and the Israeli Science Foundation (146873). M.S. gratefully acknowledges support from the Research-Associate (Non-Faculty Researchers) Program of the Planning and Budgeting Committee (PBC/VATAT), Council for Higher Education (CHE), Israel. A.P. acknowledges NIH grant K22AI177517-01. Work in the Golding lab is supported by the National Institutes of Health grant R35 GM140709, the National Science Foundation grant 2243257 (NSF Science and Technology Center for Quantitative Cell Biology), and the Alfred P. Sloan Foundation grant G-2023-19649. A.A. thanks the generous support of the Helen and Martin Kimmel Award for Innovative Investigation and the Clore Center for Biological Physics.

## DECLARATION OF GENERATIVE AI AND AI-ASSISTED TECHNOLOGIES IN THE MANUSCRIPT PREPARATION PROCESS

The authors used `Claude` for the analysis and preparing the manuscript. After using this tools, the authors reviewed and edited the content as needed and take full responsibility for the content of the published article.

## DATA AND CODE AVAILABILITY

The scRNA-seq count matrices and the smFISH data are those of Ref. [8]; the count matrices are available from the Gene Expression Omnibus (accession GSE217715). The inference code and the fitted parameters of all TUs are publicly available at https://github.com/mishashe/rnap-cell-cycle.

## SUPPLEMENTARY INFORMATION

**FIG. S1.**
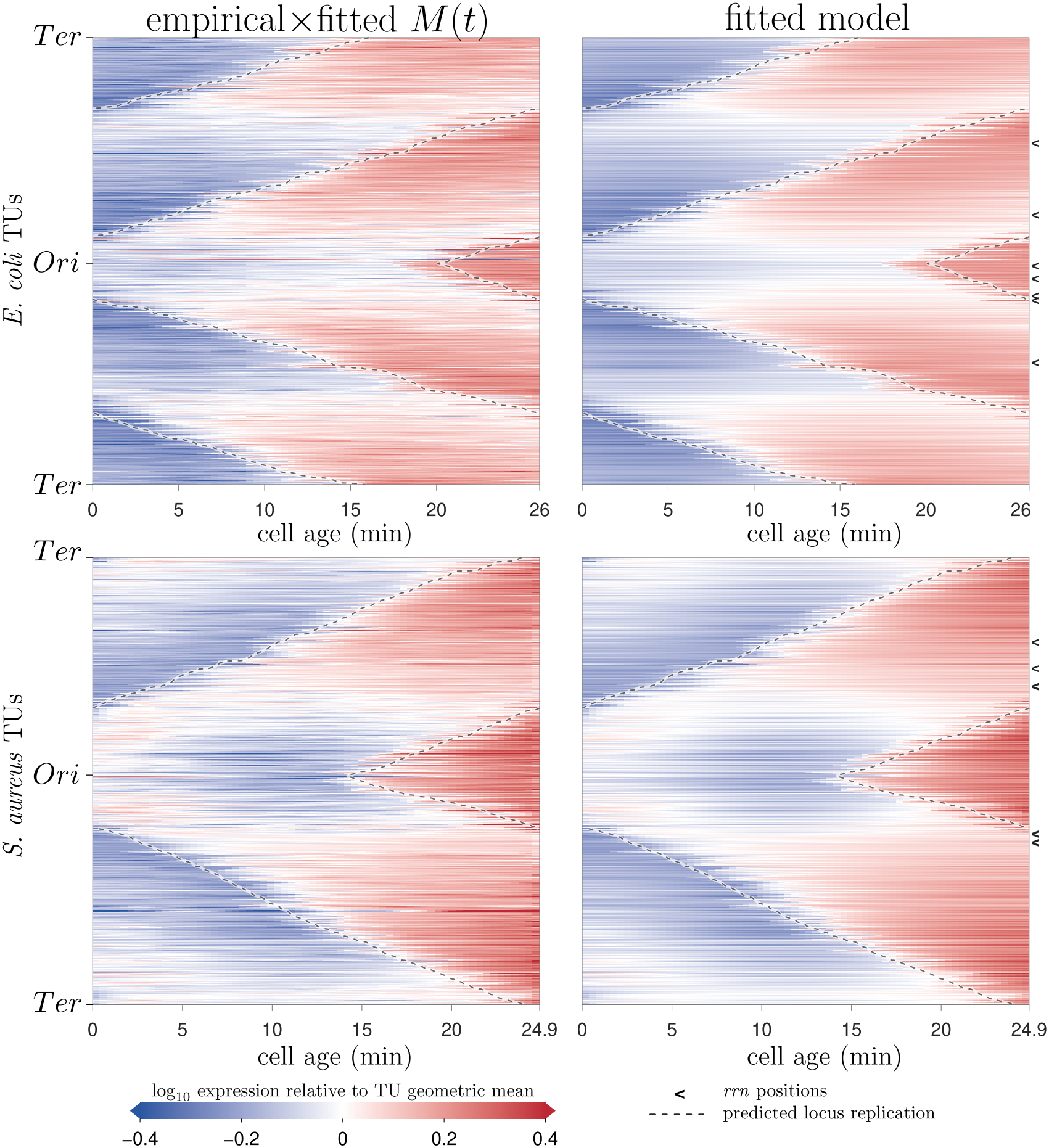
Genome-wide dynamics of mRNA numbers across the cell cycle. Same as Fig. 3, but for mRNA numbers rather than fractions: the empirical fractions multiplied by the total mRNA abundance implied by the fit, *M(t)* (left column), are compared with the model profiles, *m*_*g*_*(t)* (right column).

**FIG. S2.**
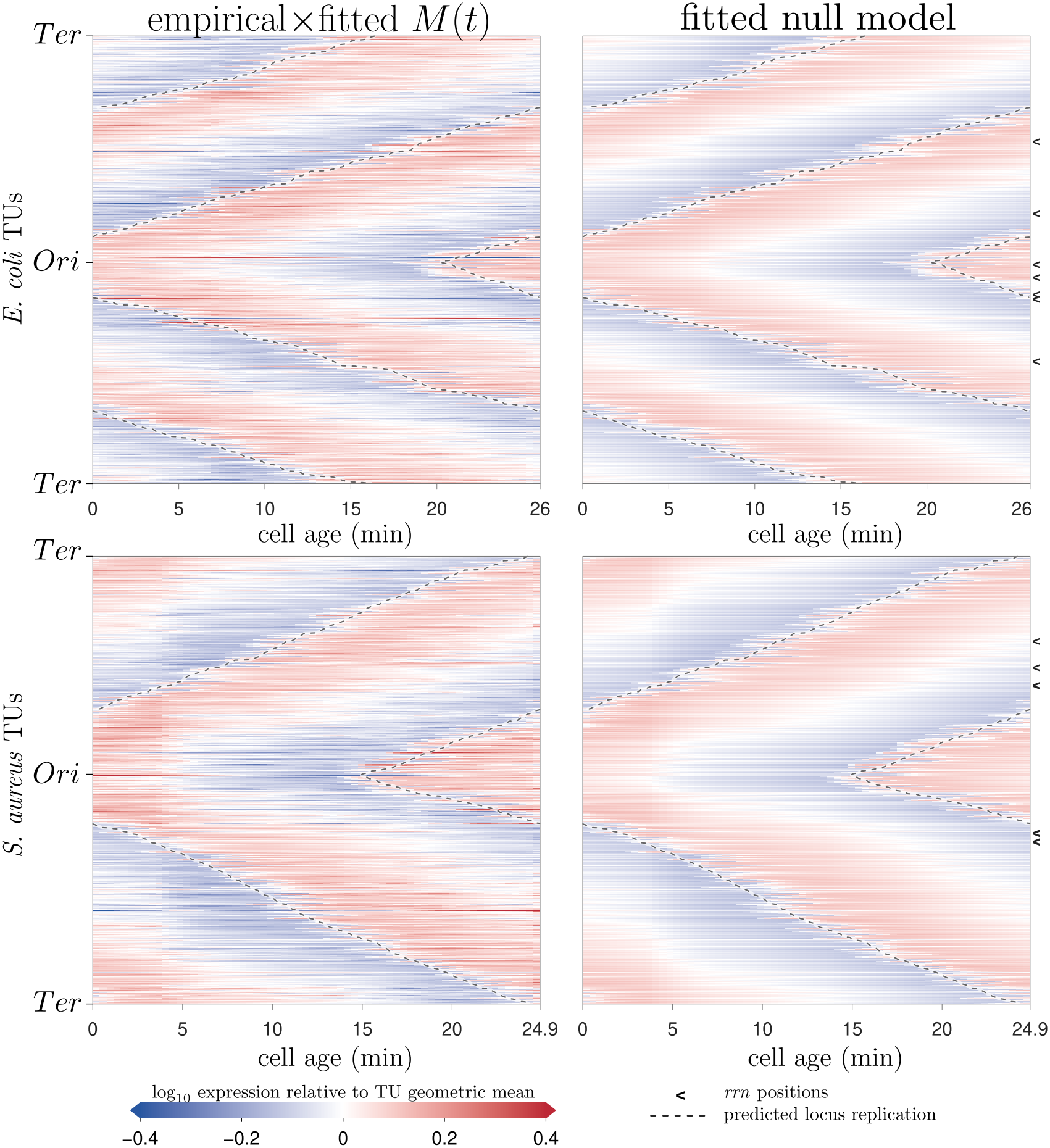
Genome-wide dynamics of mRNA fractions across the cell cycle under the null model. Same as Fig. 3, but with the profiles of the canonical null model, in which *R*_*f*_ is constant or, equivalently, all TUs are in regime II.

**FIG. S3.**
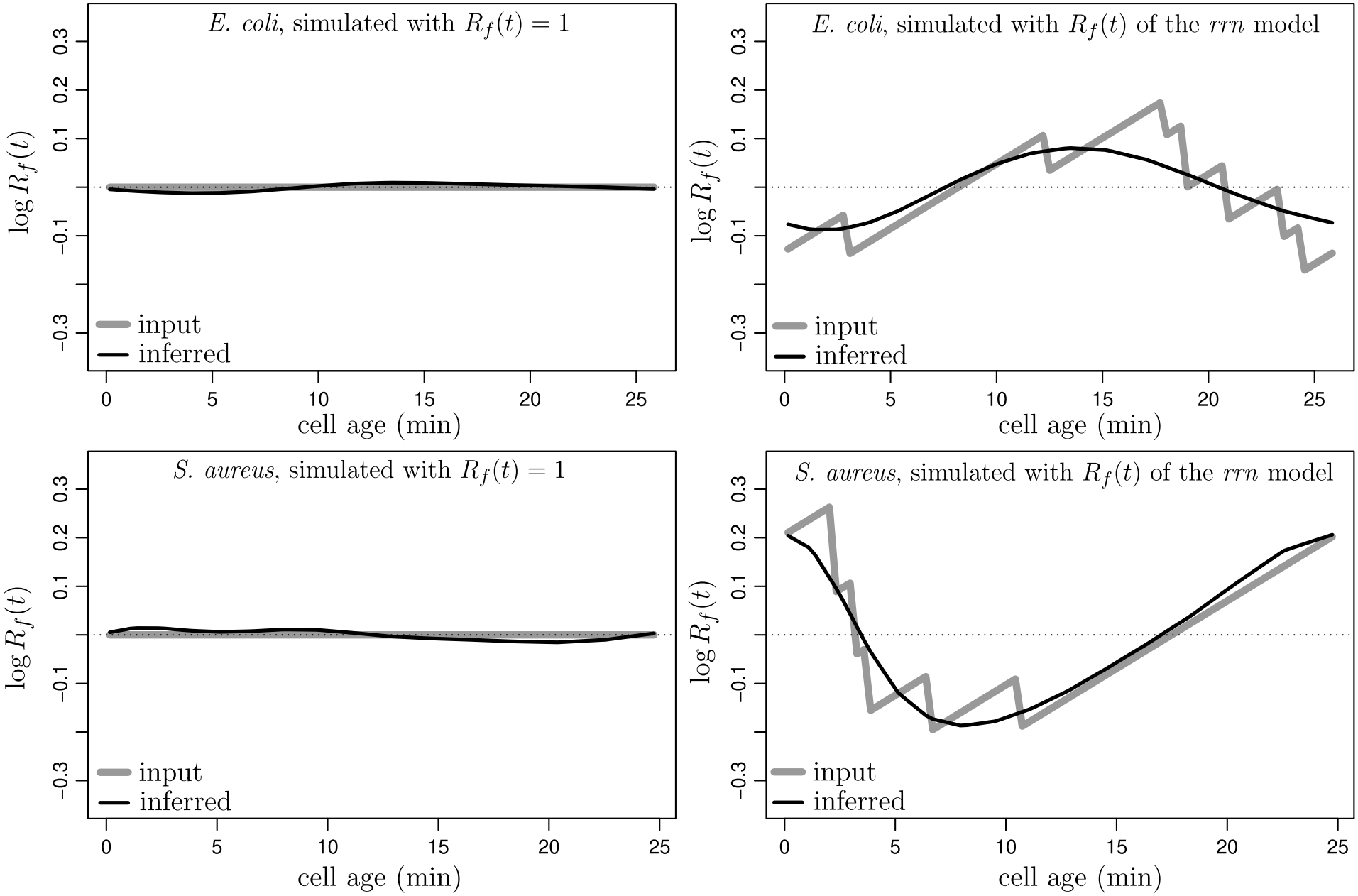
Inference of *R*_*f*_ (*t*) on synthetic cells. Input (grey) and inferred (black) log *R*_*f*_ (*t*) for cells simulated from the model with a constant *R*_*f*_ (left column) and with the *R*_*f*_ (*t*) predicted by Eq. (6) (right column), for *E. coli* (top row) and *S. aureus* (bottom row). Each inferred curve is the average of the curves obtained on the two halves of the cells (cell-split, Methods); the amplitudes of the inferred curves and their correlations with the input are given in Supplementary Note 3.

**FIG. S4.**
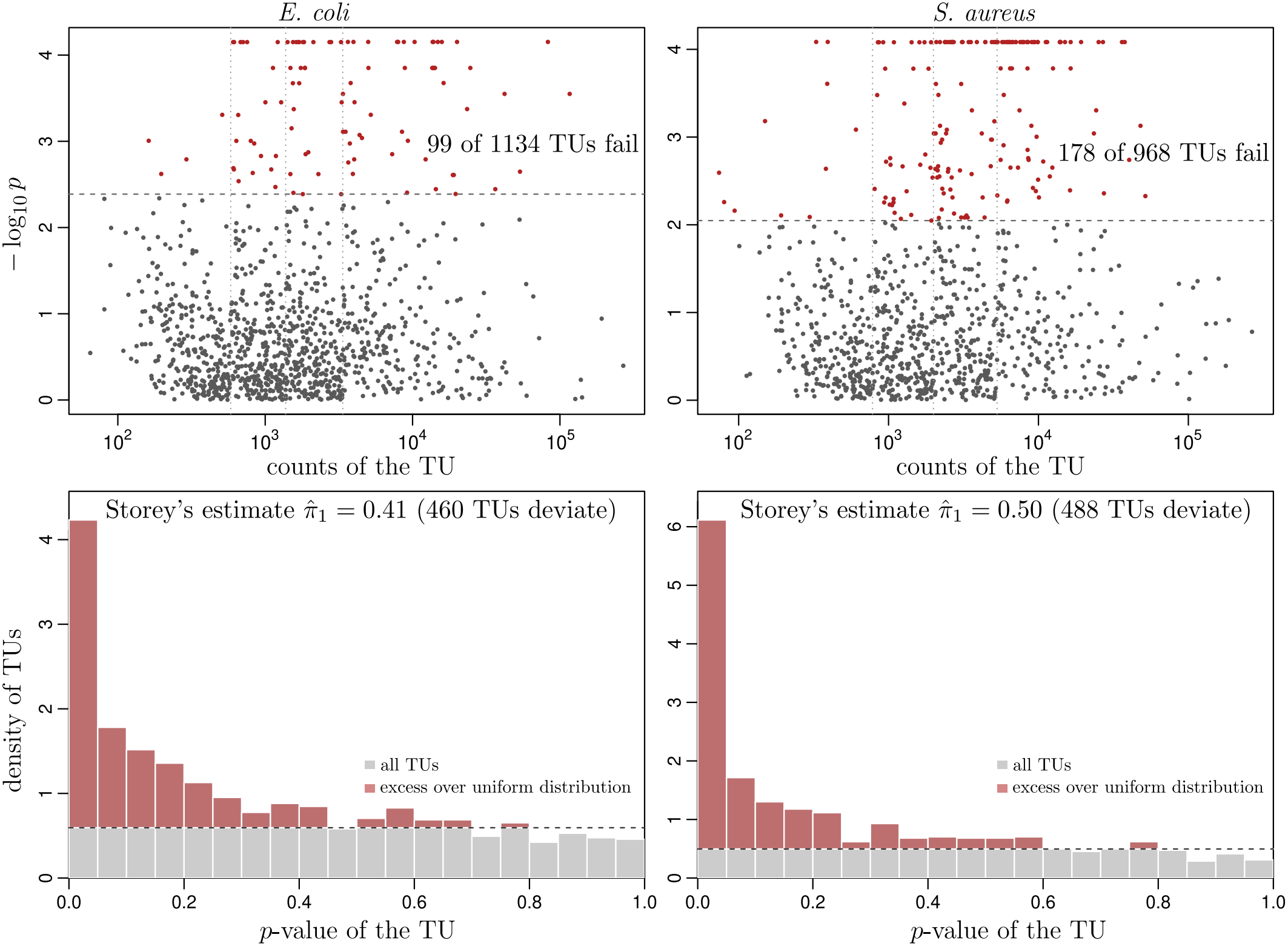
Goodness of fit of the model with a constant *R*_*f*_ (null model). Same analysis as in Fig. 6, for the fit in which *R*_*f*_ is held constant over the cell cycle; the null distribution of the deviation amplitudes is taken from synthetic replicates generated with a constant *R*_*f*_ . 99 of the 1134 *E. coli* TUs and 178 of the 968 *S. aureus* TUs fail the test, against 34 and 41 with the fitted *R*_*f*_ (*t*), and Storey’s estimate of the fraction of deviating TUs rises to 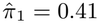 and 0.50, against 0.26 and 0.25.

**FIG. S5.**
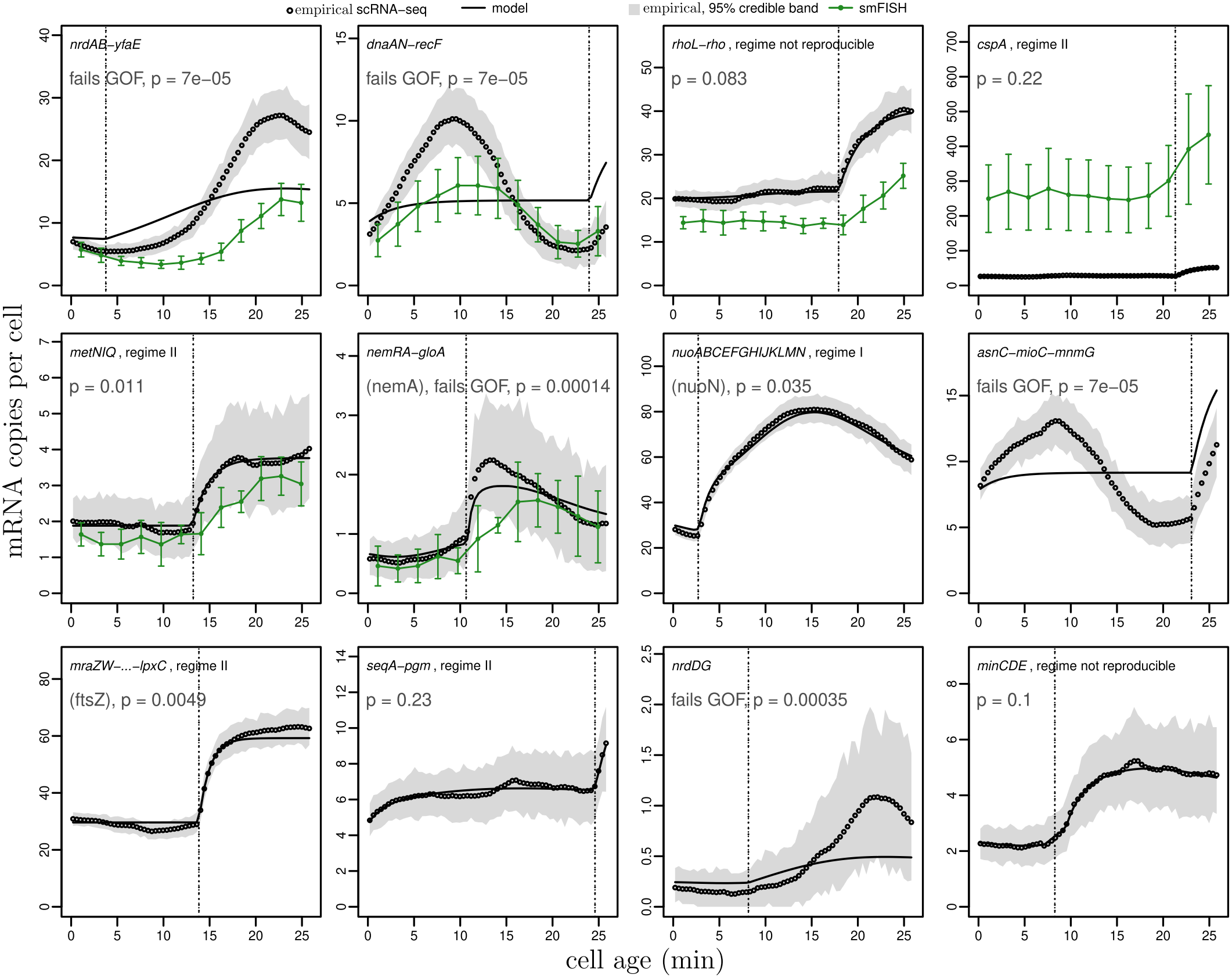
Expression profiles of selected *E. coli* TUs. The selection includes the replication-associated TUs that fail the goodness-of-fit test (*nrdAB-yfaE, dnaAN-recF, nrdDG, asnC-mioC-mnmG*; see Fig. 6), other TUs involved in DNA replication and cell division, and the TUs used to calibrate the absolute mRNA numbers. Circles: empirical profiles (the posterior-weighted average of the counts of all cells over the age, Methods) multiplied by the fitted *M*(t); solid lines: the model profile (dosage, promoter occupancy and degradation), without the per-TU deviation that the fit adds to the TUs the model does not describe; grey bands: 95% credible intervals of the empirical profiles, as in Fig. 5 (Methods); dotted vertical lines: fitted replication time of the locus. Each panel is labeled by the TU and, for the TUs that the model describes, by its regime when all ten half-fits of the five random splits of the cells agree on it (deep in regime I, deep in regime II, or intermediate; see Methods); for the TUs that fail the goodness-of-fit test no regime is given, since the model does not account for their profiles; the second line of each label gives the p-value of the goodness-of-fit test of the TU (the uncorrected p-value; with the Benjamini–Hochberg correction at a false-discovery rate of 5%, the fit fails when *p* ≤ 0.0015, Fig. 6); *mraZW-*… *-lpxC* denotes the TU *mraZW-ftsLIO-murEF-mraY-murD-ftsW-murGC-ddlB-ftsQAZ-lpxC*. Green symbols: smFISH measurements of the indicated gene [8], binned by the cell age inferred from the cell length; error bars show the standard error over two datasets. These measurements set the absolute scale of the mRNA numbers (Methods).

**FIG. S6.**
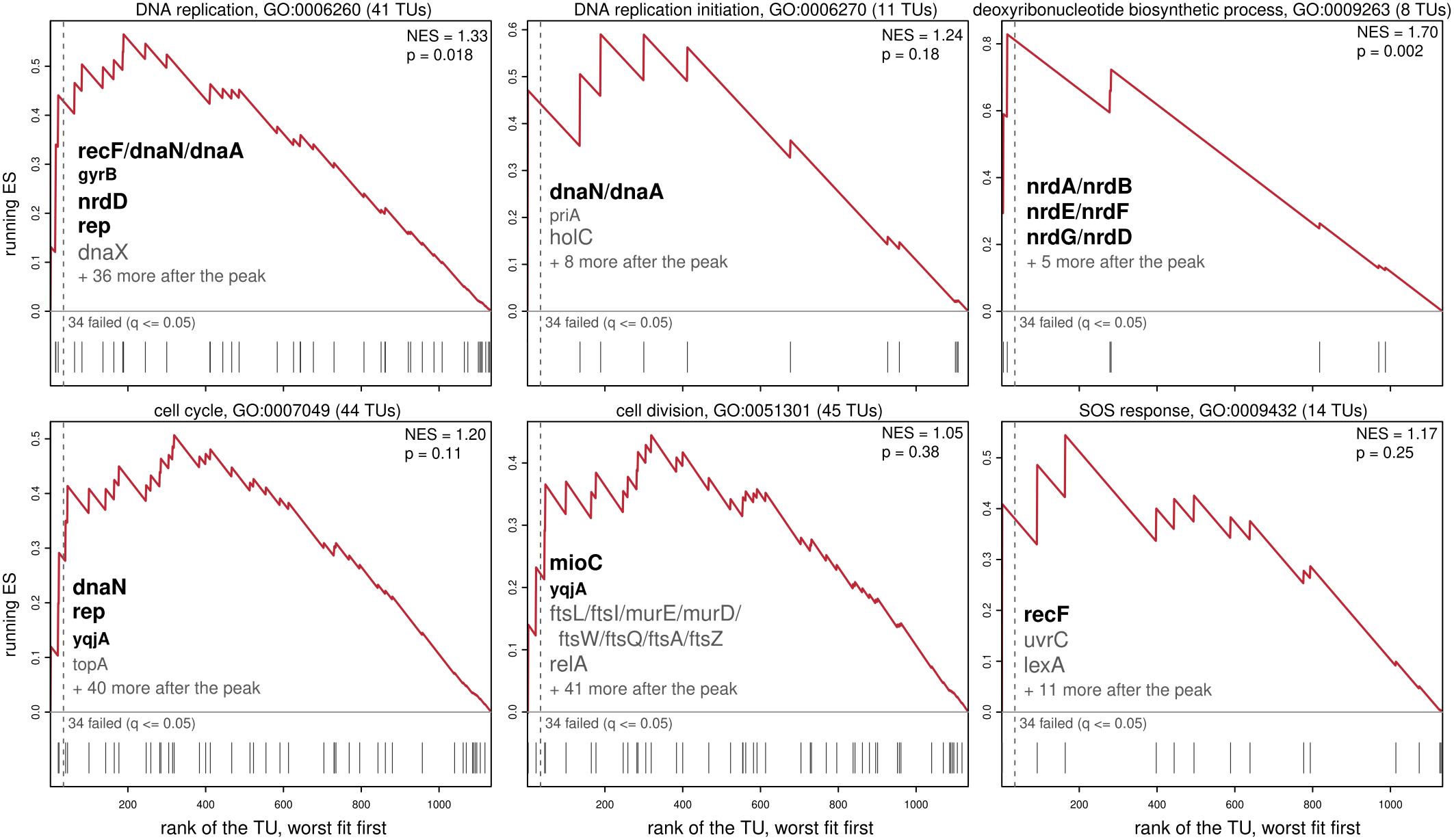
Enrichment of cell-cycle functions among the *E. coli* TUs that the model fails to fit. Gene-set enrichment analysis [82] of six Gene Ontology terms over the 1134 tested TUs, ranked by the significance of their deviation from the fitted model (worst fit first). Each panel shows the running enrichment score along the ranking, with a tick for every TU of the term; the dashed vertical line marks the 34 TUs that fail the goodness-of-fit test, and the genes of the term are listed in ranking order up to the peak of the score, those of failed TUs in bold. NES: normalized enrichment score; *p*: permutation p-value (Methods).

**FIG. S7.**
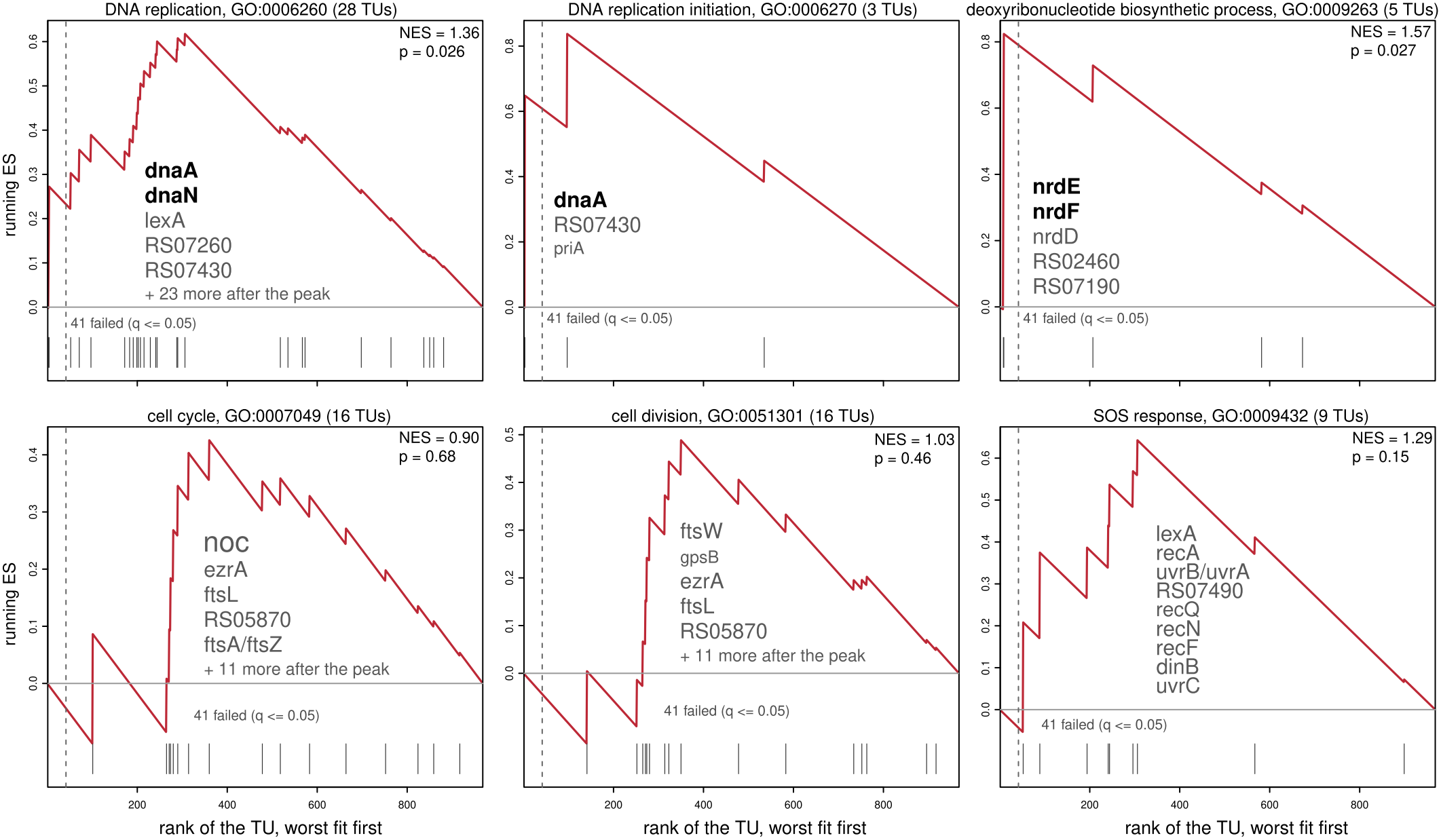
Enrichment of cell-cycle functions among the *S. aureus* TUs that the model fails to fit. As Fig. S6, for the 968 tested *S. aureus* TUs (41 failures). Gene Ontology annotation of the USA300 proteome (UniProt UP000001939), which is sparser than that of *E. coli*: “DNA replication initiation” has only three tested TUs, too few for a *p*-value.

**FIG. S8.**
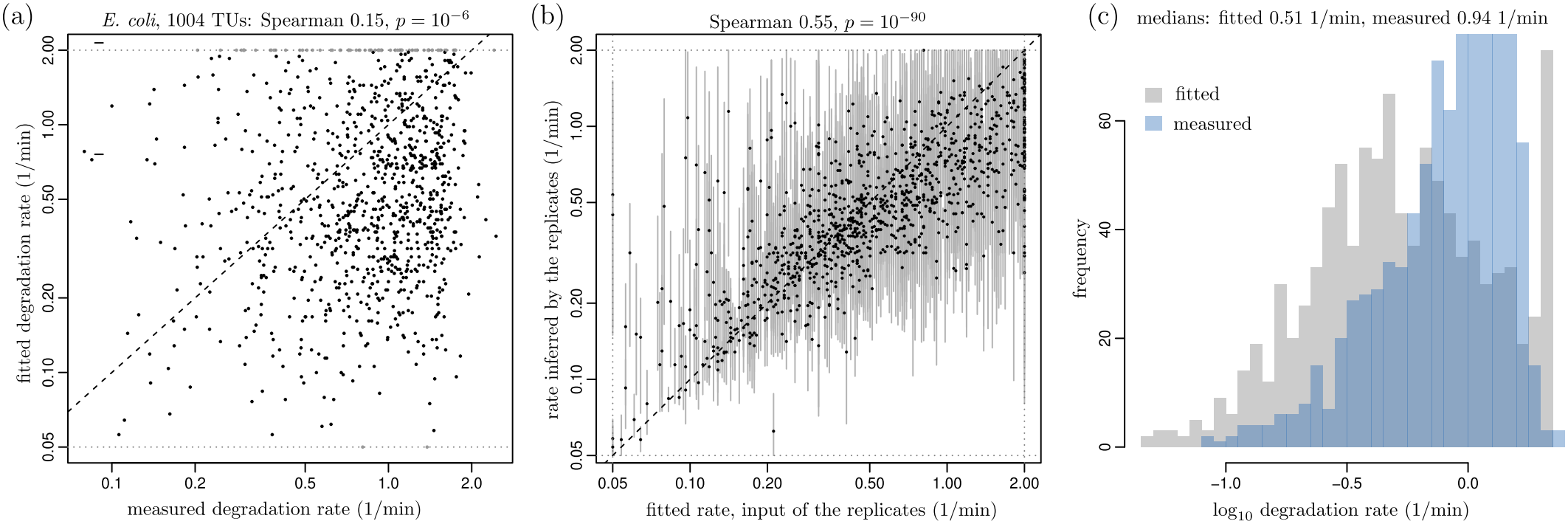
Fitted and measured mRNA degradation rates in *E. coli*. (a) Fitted γ_g_ against the rate measured in Ref. [22], taken as the median over the genes of the TU; grey points: fits at a bound of the search interval (dotted lines); dashed line: identity; vertical bar: typical uncertainty of a fitted rate, ±1 standard deviation of log_10_ γ_g_ over the synthetic replicates. (b) Median (points) and 16th to 84th percentile (grey lines) of the rate recovered on the 50 synthetic replicates, against the rate of the fit from which they were generated. (c) Distributions of the fitted (grey) and measured (blue) rates. *ρ*: Spearman correlation; p: two-sided p-value.

**FIG. S9.**
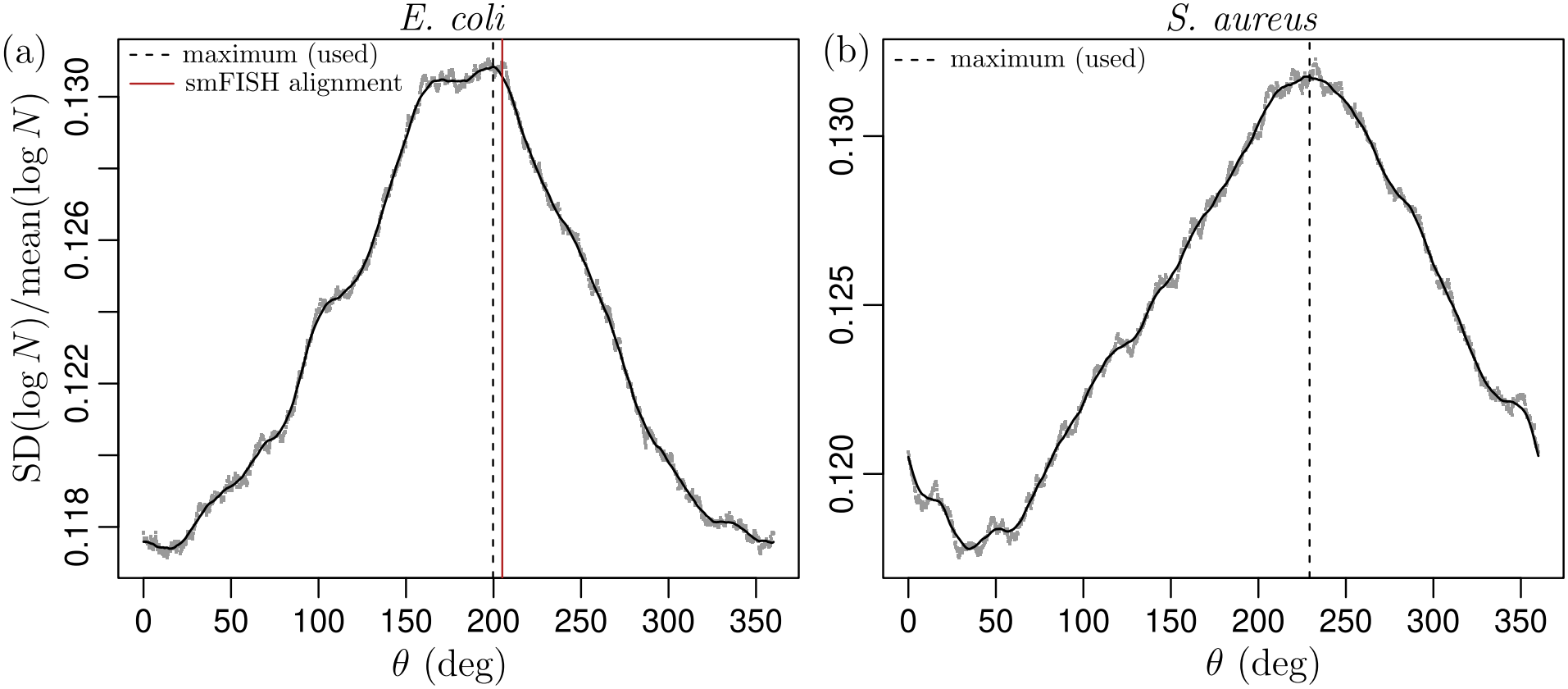
Estimation of the division angle *θ*_0_. Coefficient of variation of the logarithm of the total number of counts per cell, *N*, in a running window of 80° along the cell-cycle angle *θ* of Ref. [8], for (a) *E. coli* and (b) *S. aureus*; grey: raw statistic, black: smoothed. The maximum (dashed line) is taken as the division, because its window holds both the smallest cells, just after birth, and the largest, just before division. For *E. coli* the red line marks the division angle obtained in Ref. [8] by alignment with smFISH data, 5° away. The angle is used only to initialize the latent ages (Methods); the fitted *D* nevertheless depends on it (Supplementary Note 2)

**FIG. S10.**
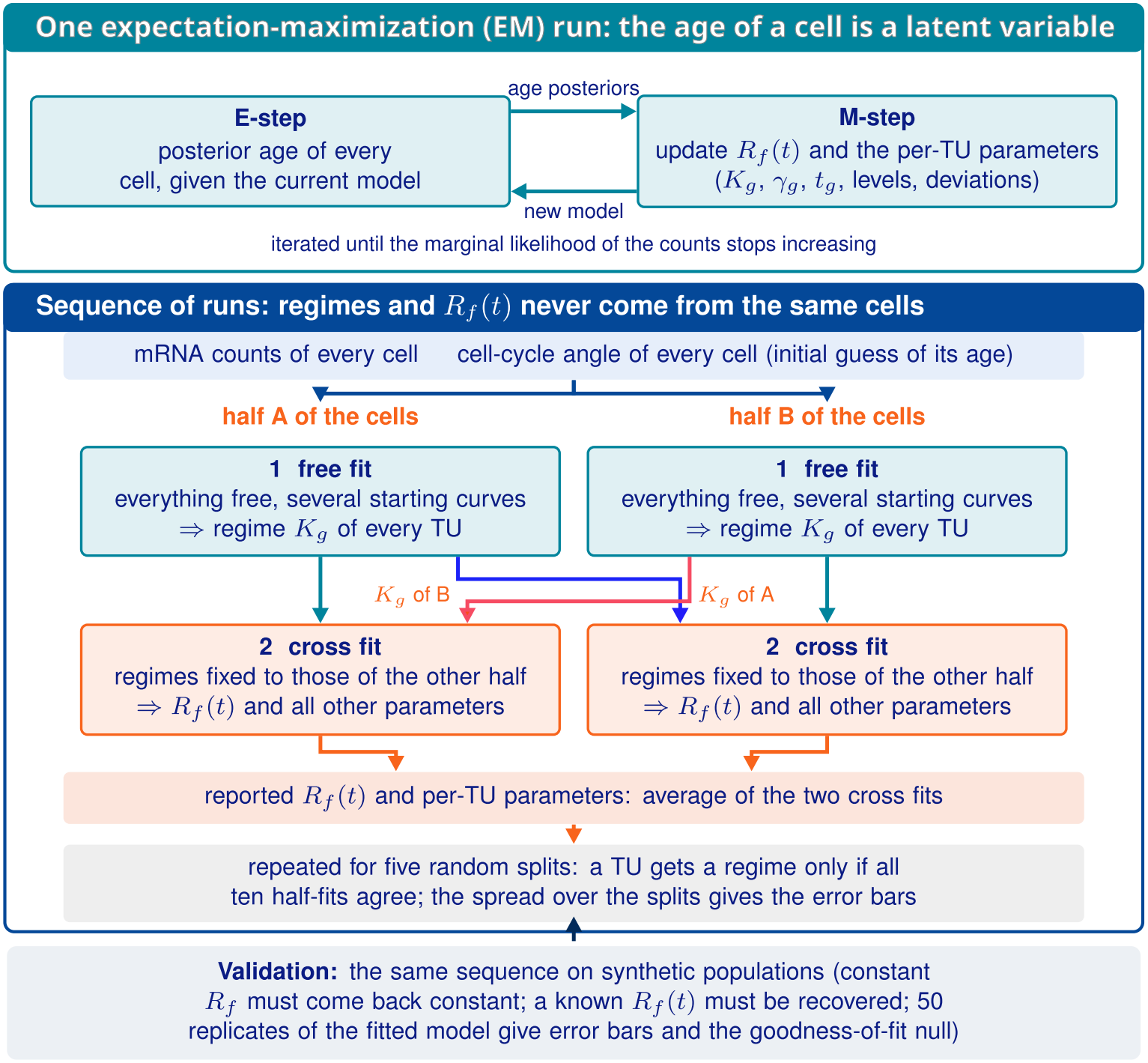
Schematic summary of the inference. Top: one EM run. The age of every cell is a latent variable: the E-step computes its posterior distribution from the current model, the M-step updates *R*_*f*_ *(t)* and the per-TU parameters with these posteriors held fixed, and the two steps alternate until the marginal likelihood of the counts stops increasing. Bottom: the sequence of runs. The cells are split at random into two halves. On each half a free fit provides the regime *K*_g_ of every TU; a cross fit then holds the regimes of the other half fixed and re-estimates *R*_*f*_ *(t)* and everything else on this half, so that the regimes and *R*_*f*_ *(t)* never come from the same cells. The reported quantities are the averages of the two cross fits. The sequence is repeated for five random splits; a TU is assigned a regime only when all ten half-fits agree, and the spread over the splits gives the error bars. The same sequence applied to synthetic populations validates the procedure (grey). See Methods for details.

**FIG. S11.**
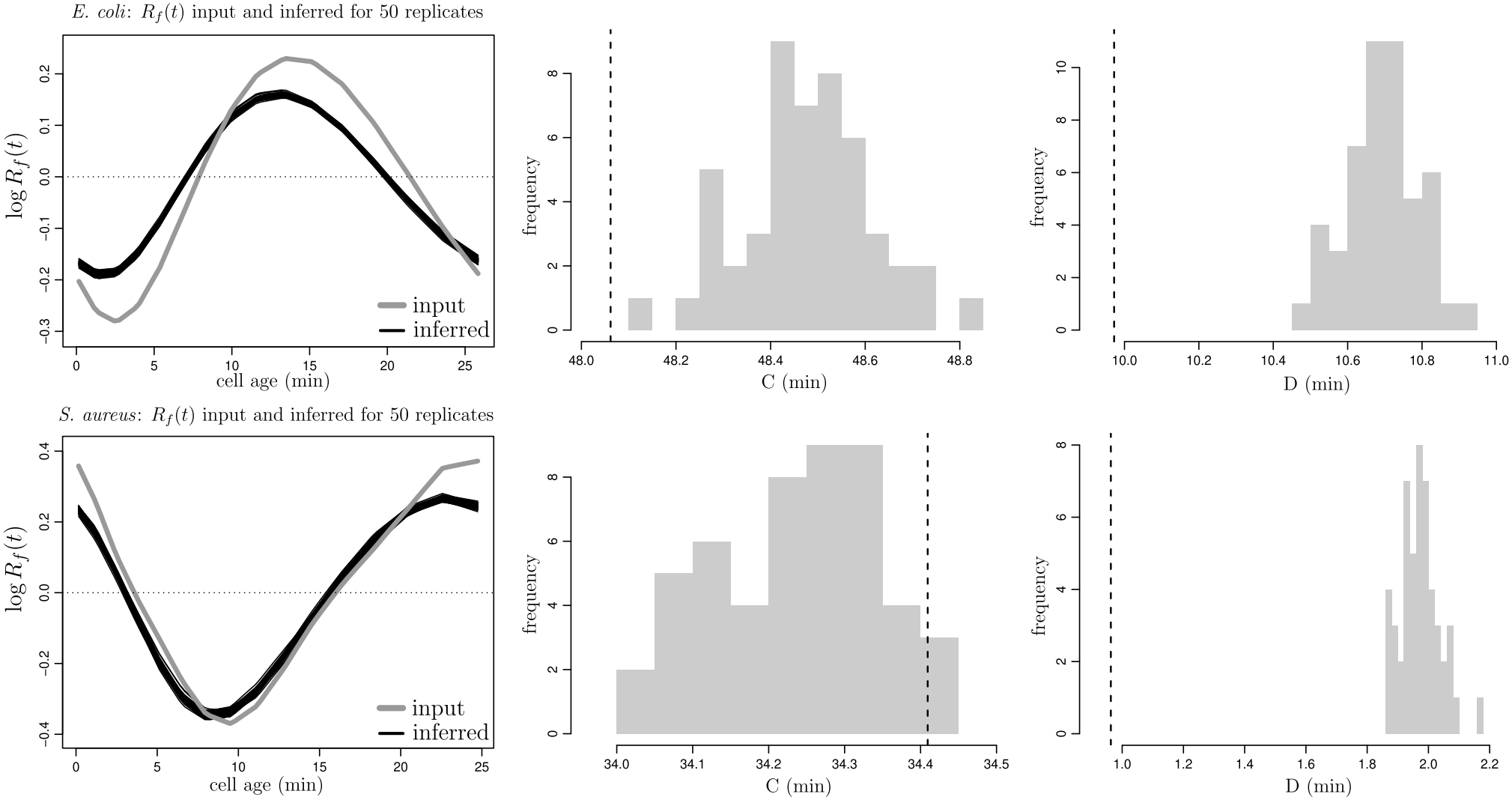
Replicate spread of *R*_*f*_ *(t)* and of the Cooper—Helmstetter parameters. Left: log *R*_*f*_ *(t)* inferred on each of the 50 replicates (black) and the input curve, that of the fit to all cells from which the replicates were generated (grey), for *E. coli* (top) and *S. aureus* (bottom). Middle and right: histograms of the fitted *C* and *D* over the replicates; the dashed line marks the input value.

### SUPPLEMENTARY NOTE 1: EVIDENCE THAT BACTERIAL PROMOTERS OPERATE IN DIFFERENT REGIMES

This note collects the evidence, summarized in the Introduction, that promoters differ in their sensitivity to the available RNAP concentration, *R*_*f*_, and that the regime of a promoter cannot be inferred from its expression level or its mean RNAP occupancy.

#### a. Both regimes are accessible

Transitions from regime I to regime II have been demonstrated *in vitro* for several promoters by varying the RNAP concentration and measuring the production of radiolabeled RNA products [21, 32, 33]. The more relevant question, however, is which regimes genes occupy *in vivo* under normal growth conditions. Several studies have suggested that changes in growth conditions or RNAP availability can drive some promoters from regime I toward RNAP saturation [30, 34, 35] (the interpretation of Ref. [34] was subsequently questioned in Ref. [67], which argued that *rrnB P2* is not a reliable proxy for *R*_*f*_ because this promoter is not constitutive).

RNAP-overproduction experiments further showed that some promoters are substantially more easily saturated than *rrn* promoters [28]. In particular, RNAP overproduction strongly increased the ratio of RNAP occupancy at the *rrn* and *uspA* promoters, indicating that the *uspA* promoter is much closer to saturation than the *rrn* promoters. Ref. [28] further proposed that promoters controlling stress-defense genes and amino acid biosynthetic operons are often saturated, or close to saturation, with RNAP. In Ref. [36], the activity of constitutive promoters was described using Michaelis–Menten kinetics, with some promoters inferred to approach saturation under fast-growth conditions. In Ref. [37], titration of cellular RNAPII levels in mammalian cells elicited heterogeneous transcriptional responses across genes, suggesting that the promoters of different genes operate in distinct RNAPII-dependent transcriptional regimes. Taken together, these results motivate a model in which individual genes have different sensitivities to *R*_*f*_, rather than one that assigns the entire transcriptome to a single regime.

#### b. The regime cannot be inferred from the expression level

The promoters of the highly expressed *rrn* operons normally operate in the unsaturated regime I, as discussed in the Introduction. Conversely, low expression does not necessarily imply RNAP limitation: a promoter can have high RNAP occupancy yet produce few transcripts if the transition to productive elongation is slow. In the absence of Hg^2+^, for instance, the transcription factor MerR traps RNAP at the promoter of the *mer* operon in a transcriptionally inactive initiation complex, maintaining high promoter occupancy while keeping expression low [84, 85]. More broadly, chromatin immunoprecipitation measurements indicate that the transition from RNAP binding to productive elongation varies substantially among promoters and is often rate limiting [38]: approximately 23% of RNAP-associated promoter peaks in *E. coli* had no detectable associated transcript, indicating that RNAP binding does not necessarily lead to productive transcription. Consistent with this distinction, models suggest that MarA can increase the transcription of the *sodA* and *micF* genes while decreasing promoter occupancy by accelerating post-binding steps [86]. Additional examples in bacteria and other organisms are reviewed in Ref. [39].

#### c. The regime cannot be inferred from the mean

*RNAP occupancy*. The mean occupancy of an RNAP-saturated promoter need not be close to unity. Consider a two-state promoter that switches between an accessible state, in which RNAP can bind, and an occluded state, in which binding is blocked—for example, by steric hindrance from a transcription factor or by topological constraints from DNA supercoiling. Such stochastic promoter switching and the resulting transcriptional bursting have been extensively studied in the context of bacterial gene regulation [40– 44, 53, 87]. If RNAP binding in the accessible state is sufficiently rapid, transcription can become insensitive to changes in *R*_*f*_ even when the promoter is accessible for only a small fraction of the time; its mean RNAP occupancy can therefore remain low despite RNAP-saturated behavior (this is the factor *f*_*g*_ of the model, see Model). Thus, neither the mean expression level nor the mean RNAP occupancy uniquely determines a promoter’s sensitivity to the available RNAP concentration.

### SUPPLEMENTARY NOTE 2: THE COOPER–HELMSTETTER PARAMETERS

The Cooper–Helmstetter parameters *C* and *D* are fitted together with the rest of the model (Methods). For the *E. coli* dataset, with a division time of *τ* = 26 min, they are *C* = 48.1 ± 0.1 min and *D* = 9.9 ± 0.1 min; the two halves of the cells give 48.2 and 48.0 min for *C* and 9.8 and 10.0 min for *D*, and five random splits of the cells 48.18 ± 0.06 and 9.81 ± 0.04 min. The errors are the spread over 50 synthetic replicates of the dataset (Supplementary Note 3); the replicates recover their input *C* to within 0.4 min and *D* to within 0.7 min, which bounds the systematic error.

Our *C* agrees with the *C* period of approximately 50 min inferred by Pountain *et al*. [8] from the same dataset. Their alignment of the scRNA-seq profiles with cell-length-resolved smFISH measurements placed *oriC* replication at a cell length of approximately 5.2 *µ*m, against a birth length of 3.34 *µ*m; assuming exponential growth, this is an *oriC* replication time of *t*_ori_ = *τ* log_2_(5.2*/*3.34) ≃ 16.6 min after birth and hence *D* = (*τ* − *C* − *t*_ori_) mod *τ* ≃ 12.3 min, close to our fitted value. Pountain *et al*. also estimated the timing of *oriC* replication from DAPI staining, obtaining a considerably shorter cell length of approximately 4.0 *µ*m, that is, replication about 6.8 min after birth and *D* ≃ 22 min. The authors themselves regarded this estimate as uncertain: about half of the observations were excluded from the analysis, and the DAPI-based estimate differed substantially from the one obtained by aligning the scRNA-seq and smFISH data. In classical measurements on fast-growing *E. coli* B/r (*τ* ≤ *C* + *D*) the *C* period is 42 min and the *D* period 14 to 22 min depending on the substrain [61, 65], so that replication initiates 16 to 22 min after birth at *τ* = 26 min; our fit, with *C* longer and *D* shorter than these values, places initiation at 20 min, inside this range.

For the *S. aureus* dataset, with a division time of *τ* = 24.9 min, the fitted parameters are *C* = 34.7 ± 0.1 min and *D* = 0.9 ± 0.1 min (both halves give *C* = 34.7 min and *D* = 0.9 min; five random splits 34.66 ± 0.06 and 0.91 ± 0.02 min), recovered on the replicates to within 0.2 and 1.0 min. Note that *D* enters the model only through (*τ* − *C* − *D*) mod *τ* and is therefore determined only modulo the division time: a small positive *D* (termination just before division) cannot be distinguished from *D* slightly below *τ* (termination shortly after birth); the fitted value shows only that termination and division are close to each other.

This conclusion rests, however, on the division angle *θ*_0_ (Methods, Initialization of the cell ages). The counts determine the order of the cells along the cycle and the timing of the dosage steps relative to each other, but the position of the division along the cycle is fixed only by the prior age distribution, and the inferred ages stay close to the ages with which they were initialized. The fitted *D* therefore follows *θ*_0_: when *θ*_0_ is shifted by 30°, *D* changes by 2–2.5 min. In *E. coli, θ*_0_ is confirmed by the smFISH alignment (Fig. S9); in *S. aureus* there is no such check. The *θ*_0_ that we use gives the largest likelihood among the values scanned (steps of 30°), but a shift of −90° to −120°, which gives *D* ≈ 7 min, lowers the log-likelihood, summed over the two halves of the cells, by only about 650–1100, less than the gain of a varying *R*_*f*_ (*t*) over a constant one (about 1900).

An independent estimate is provided by the microscopy of chromosome segregation in *S. aureus* of Ref. [66]. In an exponentially growing population with the Cooper–Helmstetter cycle, the ratio of origin to terminus copies is 2^*C/τ*^ and the mean number of termini per cell is 2^*D/τ*^ . The origin-to-terminus ratio of 2.49 measured there by marker-frequency analysis gives *C* = *τ* log_2_ 2.49 ≈ 32.8 min at our *τ*, close to our 34.7 min. From the reported fractions of cells with one and two terminus foci at the successive stages of the cell cycle (nearly all newborn cells have a single terminus focus, and a substantial fraction of the cells have two well before division) we estimate a mean of about 1.25 termini per cell, that is, *D* ≈ *τ* log_2_ 1.25 ≈ 8 min, well above our fitted 0.9 min, for which this mean would be 1.03. We therefore repeated the fit of the two halves of the cells with the division forced to this position (*θ*_0_ shifted by −100°). It gives *D* = 7.9 min and *C* = 34.4 min, with a log-likelihood lower by 544 (summed over the two halves). This decrease is significant, but small compared with the gain of a varying *R*_*f*_ (*t*) over a constant one, which remains 815 and 728 on the two halves (against 970 and 958). The forced fit is the original solution rotated along the cell cycle: since the counts determine the order of the cells and the timing of the dosage steps relative to each other, but not where along this order the division lies, the ages of the cells, the replication times of all loci and the curve *R*_*f*_ (*t*) shift together by the change in *D*. Indeed, the curve log *R*_*f*_ (*t*) of the forced fit coincides with the original curve shifted by 99° in the phase of the cell cycle (correlation 0.99), and the fitted replication times of the TUs move by 6.9 min (median), against a change of 7.0 min in *D*. The relation between *R*_*f*_ (*t*) and the replication of the *rrn* operons is therefore preserved: the *rrn*-like maximum is selected on both halves, the amplitude of log *R*_*f*_ (*t*) is unchanged (0.229 against 0.231), and 84% of the TUs keep their regime. The correlation of the inferred curve with Eq. (6) is lower, 0.81 against 0.91. Our conclusions thus do not depend on the value of *D*, which our analysis leaves undetermined within this range; the *S. aureus* results reported in this work are those of the fit with the *θ*_0_ estimated from the counts.

### SUPPLEMENTARY NOTE 3: VALIDATION OF THE INFERENCE ON SYNTHETIC CELLS

The inference of *R*_*f*_ (*t*) was tested on the control populations described in the Methods (Synthetic cells): for a constant input *R*_*f*_ (negative control) it must return a constant, and for the *R*_*f*_ (*t*) predicted by Eq. (6) (positive control) it must return the input. Figure S3 shows the input and the inferred *R*_*f*_ (*t*) for the four cases.

In both organisms the constant input is returned as a constant: the amplitude of the inferred curve (the standard deviation of log *R*_*f*_ over the cycle) is 0.007 in *E. coli* and 0.010 in *S. aureus*, against 0.13–0.23 on the real data, and the likelihood gain of a varying *R*_*f*_ over a constant one is at most 11 log-units, against 370–970 per half on the real data. The predicted input is returned with its shape, with correlations of 0.90 (*E. coli* ) and 0.95 (*S. aureus*) between input and inferred curves; the inferred curve is smooth, so that it follows the steps of the input only on average. The amplitude is recovered at about two thirds in *E. coli* (0.058 for an input of 0.091), where the stronger roughness penalty that the real data require damps it, and fully in *S. aureus* (0.134 for 0.135). The two halves of the cells give the same curve (correlation 1.00) in the positive controls, and in the negative controls the residual curves of the two halves are too small to carry a shape. The implied total mRNA agrees with that of the simulated population to within 0.01–0.03 in log_2_ in all four cases. The Cooper–Helmstetter parameters are recovered as well: the *E. coli* controls return *C* = 49.4–49.8 min and *D* = 10.4 min (true values 49.1 and 10.6), the *S. aureus* controls *C* = 34.1–34.9 min and *D* = 1.4–1.7 min (true 33.8 and 1.1). Finally, 50 populations were simulated from the fitted model of each organism (all cells), with its inferred *R*_*f*_ (*t*), *C* and *D* as input, and fitted with the cell-split procedure from the *rrn*-like starting point alone (Fig. S11). Every replicate returns the input curve (correlation 0.97 ± 0.01 in *E. coli*, 0.98 ± 0.00 in *S. aureus*; minimum 0.95) with the two halves in agreement (minimum correlation 0.99), so that none of the replicates leaves the *rrn*-like maximum. The spread of log *R*_*f*_ (*t*) over the replicates is below 0.01 at every age and that of log_2_ *M* (*t*) below 0.005; these spreads are the statistical errors of the curves. The amplitude comes back at 0.121 ± 0.003 for an input of 0.174 (*E. coli* ) and 0.216 ± 0.003 for 0.246 (*S. aureus*). The input is the curve of the free fit to all cells; on the real data the cell-split estimate from the same cells has the same shape (correlation 0.998 and 1.00 with the free all-cells curve) but a smaller amplitude, 0.134 and 0.231. The cell-split step therefore damps the amplitude by the same 25–30% and 10% on the real data as on the replicates: the roughness penalty, whose weight is fixed, acts on half the cells in each cross fit, so that its relative weight doubles. The offset is a property of the procedure and not a failure to recover the input, and the inferred amplitudes on the real data are lower bounds by about these factors. The fraction of TUs deep in regime I is overestimated on the replicates, 39 ± 1% for inputs of 30% and 32%, because TUs near the boundary are pushed across it; the regime fractions of the real data carry this bias.

### SUPPLEMENTARY NOTE 4: COMPARISON OF THE REGIME ASSIGNMENTS WITH DIRECT MEASUREMENTS

Several *E. coli* promoters whose response to RNAP availability has been measured directly provide consistency checks; we restrict the comparison to TUs whose regime is reproducible, that is, the same in all ten half-fits of the five random splits of the cells (Methods). Gummesson *et al*. [28] overproduced E*σ*^70^ in cells growing in a glucose–amino-acid M9 medium and found that the expression of the *rrn* and ribosomal-protein genes rose, whereas that of a *thrABC* promoter fusion did not rise but fell, as expected of a promoter that is already saturated with RNAP; *thrLABC* is in regime II in all ten half-fits, in agreement. The *uspA* promoter, whose RNAP occupancy in the same work increased far less than that of the *rrn* promoters, is in regime II in nine of our ten half-fits and intermediate in the tenth, just short of our criterion. Gerosa *et al*. [36] measured the activity of promoters made constitutive by the removal of their transcription-factor sites as a function of the growth rate in 18 media and described each by a Michaelis–Menten law in the growth rate, interpreted as saturation by the free RNAP, whose concentration rises with the growth rate [34, 67]; the growth rate of half-saturation, *K*_*m*_, ranges from 0.2 to 1.9 h^*−*1^ among their promoters. At the growth rate of our data (ln 2*/τ* = 1.6 h^*−*1^) the *epd* promoter (*K*_*m*_ = 0.39 h^*−*1^) and the *argCBH* promoter (0.45 h^*−*1^) are at about 80% of their maximal activity, that is, nearly saturated, whereas the *pykF* and *kbl* promoters (1.7 and 1.6 h^*−*1^) are only half saturated. We find *epd-pgk-fbaA* and *argCBH* in regime II in all ten half-fits, in agreement. *pykF* and *kbl-tdh* are not assigned reproducibly: their half-fits return an intermediate *K*_*g*_ in seven and five of the ten cases and regime I or II in the others, which is what one expects of a promoter near half-saturation, whose *K*_*g*_ lies in the narrow intermediate band between the two regimes. The one disagreement is *argD* (*K*_*m*_ = 1.15 h^*−*1^, 60% of maximal activity in the constitutive reporter), which is in regime II in all ten half-fits; on the chromosome this promoter is strongly repressed by ArgR, which the constitutive reporter lacks. These experiments were performed in other media and partly with engineered reporters, so the comparison is qualitative; within that limit, the regime assignments agree with the direct measurements. The comparison is summarized in Table S1.

**TABLE S1.** Regime assignments of *E. coli* TUs whose response to RNAP availability has been measured directly. First column: the TU that contains the promoter. Second column: the direct measurement. Reference [28] overproduced RNAP and followed the response of individual promoters; a promoter whose expression or RNAP occupancy does not rise with the RNAP concentration is already saturated. Reference [36] measured, in 18 growth media, the activity of promoters made constitutive by the removal of their transcription-factor binding sites, and described its dependence on the growth rate *µ* by the saturating form *µ/*(*µ* + *K*_*m*_), interpreted as saturation of the promoter by free RNAP, whose concentration rises with the growth rate; *K*_*m*_ is the growth rate at which the promoter reaches half of its maximal activity. The saturation quoted in the table is *µ/*(*µ* + *K*_*m*_) at the growth rate of our data, *µ* = ln 2*/τ* = 1.6 h^*−*1^. A promoter that is about 80% saturated is expected in regime II, and a promoter that is about half saturated is expected in the intermediate range between the two regimes. Third column: the regimes obtained in the ten half-fits of the five random splits of the cells (Methods); a regime is assigned to a TU only when all ten agree. Fourth column: whether our half-fits are consistent with the direct measurement; this includes *uspA, pykF* and *kbl-tdh*, to which no regime is assigned because the ten half-fits do not all agree. For *argD* the comparison is not like for like: on the chromosome this promoter is repressed by ArgR, whereas the reporter of Ref. [36] is constitutive, so that the two measurements refer to different states of the promoter.

| TU | Direct measurement | Our assignment (ten half-fits) | Agreement |
|---|---|---|---|
| *thrLABC* | expression falls on RNAP overproduction: saturated [28] | regime II in 10 | yes |
| *uspA* | RNAP occupancy rises far less than at *rrn* [28] | regime II in 9, intermediate in 1 | yes |
| *epd-pgk-fbaA* | *K<sub>m</sub>* = 0.39 h<sup>−1</sup>, 80% saturated [36] | regime II in 10 | yes |
| *argCBH* | *K<sub>m</sub>* = 0.45 h<sup>−1</sup>, 80% saturated [36] | regime II in 10 | yes |
| *pykF* | *K<sub>m</sub>* = 1.7 h<sup>−1</sup>, half saturated [36] | intermediate in 7, regime I or II in 3 | yes |
| *kbl-tdh* | *K<sub>m</sub>* = 1.6 h<sup>−1</sup>, half saturated [36] | intermediate in 5, regime I or II in 5 | yes |
| *argD* | *K<sub>m</sub>* = 1.15 h<sup>−1</sup>, 60% saturated [36] | regime II in 10 | no |

### SUPPLEMENTARY NOTE 5: FITTED VERSUS MEASURED DEGRADATION RATES

Figure S8 compares the fitted rates *γ*_*g*_ of *E. coli* with those of Ref. [22]. The correlation is weak (*ρ* = 0.15) because an individual rate is poorly determined: over the synthetic replicates the standard deviation of log_10_ *γ*_*g*_ is 0.23 (median over the TUs off the bounds of the search interval), and the rates recovered on the replicates scatter about their input over most of the range (Fig. S8b). The comparison includes all 1004 TUs with a measured rate. The precision of a fitted rate improves with the expression level of the TU: the standard deviation of log_10_ *γ*_*g*_ over the replicates falls from 0.33 in the lowest quartile of expression (total counts of the TU) to 0.11 in the highest. The correlation with the measured rates behaves accordingly: *ρ* = 0.09, −0.04 and −0.03 in the three lower quartiles (none significant) and *ρ* = 0.46 (*p* = 2 × 10^*−*15^, 271 TUs) in the highest; for the 10% most highly expressed TUs it is 0.49. The medians differ by a factor of two (0.51 against 0.94 min^*−*1^). We do not attribute this to the different growth conditions (LB here, glucose minimal medium there): Ref. [22] found the degradation rates weakly dependent on the growth condition, and genome-wide half-lives measured on glucose at different growth rates become shorter at faster growth [88]. A factor of two is within the systematic uncertainties of both quantities. The fitted rate is an effective relaxation rate inferred from the shape of the cell-cycle profile, and its median is recovered about 15% too low on the synthetic replicates; the absolute rates measured by transcription arrest differ several-fold between studies, with 80% of the half-lives of Ref. [89] between 3 and 8 min against a median of 0.7 min in Ref. [22]. For one transcript the comparison can be made individually. The fitted *ompA* rate is 0.091 min^*−*1^ (half-life 7.6 min; both halves and all synthetic replicates agree within 10%), against 0.14 min^*−*1^ (half-life 5.0 min) measured in minimal medium [22]. The difference is in the expected direction, since the *ompA* transcript is known to live longer at faster growth [90].

### SUPPLEMENTARY NOTE 6: THE EM OPTIMIZATION PROCEDURE

Here we describe the expectation-maximization (EM) procedure of fitting the model parameters in detail.

#### The quantity that is maximized

Cell *c* has counts y_*c*_ and an unknown age. The ages live on a grid *t*_1_, …, *t*_*A*_ with the steady-state prior 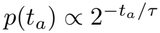, ∑_*a*_ *p*(*t*_*a*_) = 1, the same for every cell. The model gives, for every age, the probability of the counts, *P* (y_*c*_ | *t*_*a*_, *θ*); *θ* stands for all model parameters. The probability of the counts of the cell under the model is the sum over the possible ages,

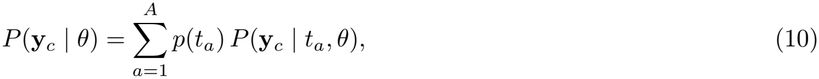

The model of the counts of a cell at age *t*_*a*_ is the Dirichlet-multinomial (DM) with the model fractions *ψ*_*g*_(*t*_*a*_) and concentration *α*. Its log-likelihood, up to terms that do not depend on the parameters, is

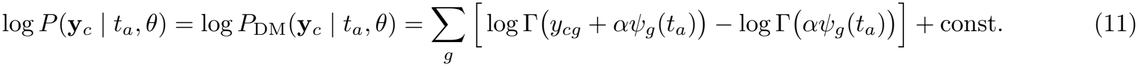

The log-likelihood of the data set is

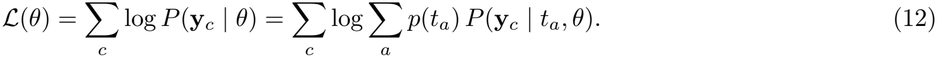

The fit maximizes ℒ (*θ*), minus the roughness penalty on the knots of *R*_*f*_ (*t*) and the penalty on the per-TU deviations (Methods, Maximization), and so finds the optimal set of model parameters *θ*. The penalties depend on the parameters only and not on the ages of the cells; they are subtracted from *Q* in the M-step and are omitted from the formulas below. In the following we summarize the analytic steps and the approximation that allow this maximization to be carried out in a reasonable time.

#### Its derivative

Take the derivative of the contribution of one cell with respect to any parameter *θ*_*k*_. The chain rule for log of a sum is given by

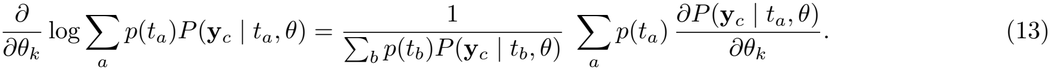

Using *∂P* = *P ∂* log *P* on each term of the sum one gets

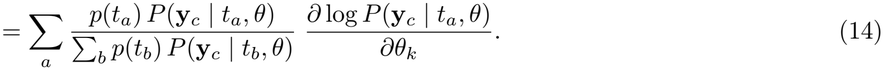

Defining the posterior probability that cell *c* has age *t*_*a*_, given its counts and the current model parameters (Bayes’ rule; the denominator is the marginal (10), the normalizing constant that makes the posterior sum to one),

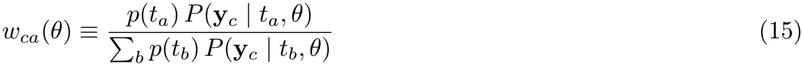

one gets

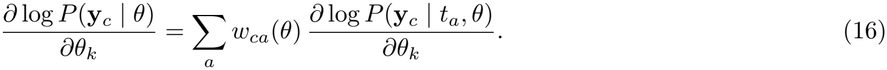

Summing over the cells, the gradient of the marginal log-likelihood is

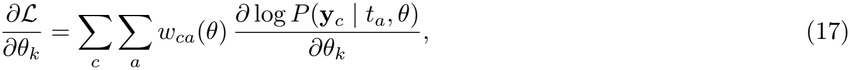

a posterior-weighted sum of the gradients one would have if the age of each cell were known. The maximum of ℒ is where this vanishes.

#### What EM does with it

EM solves *∂*ℒ*/∂θ* = 0 by alternation: freeze the weights at their current values, *w*_*ca*_ = *w*_*ca*_(*θ*^old^) (E-step), and solve for *θ* with the weights held fixed (M-step), which is the maximization of

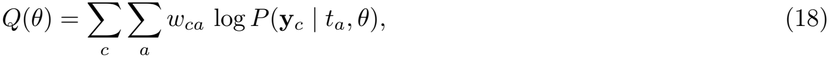

whose gradient is (17) with the weights frozen. This procedure leads to an increase of ℒ, as follows from Jensen’s inequality: for any weights *w*_*ca*_ ≥ 0 summing to one over *a*,

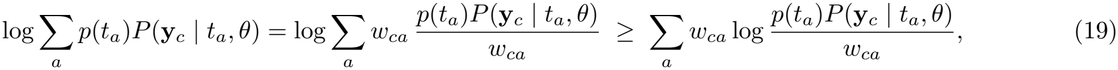

with equality exactly when *w*_*ca*_ ∝ *p*(*t*_*a*_)*P* (y_*c*_ | *t*_*a*_, *θ*), i.e. when the weights are the posterior at *θ*. The right-hand side is *Q*(*θ*) plus terms that do not depend on *θ*. The marginal likelihood is also what the E-step returns as a by-product, since it is the denominator of *w*_*ca*_.

#### Why maximizing *Q* is as good as maximizing ℒ

Write the bound (19) for the whole data set, with the weights frozen at the posterior of the current parameters *θ*^old^:

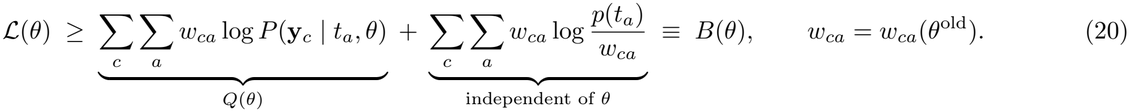

*B* touches ℒ at the current parameters, *B*(*θ*^old^) = ℒ (*θ*^old^), because Jensen’s inequality is an equality when the weights are the posterior at the same *θ*, and it lies below ℒ everywhere else. Hence, for the *θ*^new^ chosen by the M-step,

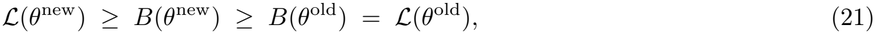

the middle step being the M-step (*θ*^new^ increases *Q*, and *B* differs from *Q* by a constant). Every iteration raises the marginal likelihood by at least as much as it raises *Q*, and the increase stops only where *B* and ℒ have the same slope, i.e. where (17) vanishes: a stationary point of ℒ itself. (The two functions touch at *θ*^old^ with the same tangent, since the gradient of *B* there is (17).) So maximizing *Q* repeatedly is a way of maximizing ℒ, not a substitute for it; the fixed points are the same, and ℒ never goes down on the way. This guarantee holds when *Q* is built from the same *P* (y_*c*_ | *t*_*a*_, *θ*) as ℒ; our M-step uses the multinomial form of *Q* instead, for the reasons given in the next subsection and with the consequences described in the last one.

#### Why maximizing *Q* is easier

The numbers quoted from here on are those of *E. coli*. The objective ℒ is a sum over cells of the *logarithm of a sum* over ages. Inside that logarithm all TUs are coupled: the probability of a cell at age *t*_*a*_ is a product over all TUs, so changing one parameter of one TU changes the posterior age of every cell and thereby the fit of every other TU. A direct maximization is a joint problem in several thousand parameters (*γ*_*g*_, *K*_*g*_, *t*_*g*_, the prefactor and four deviation coefficients for each of 1134 TUs, the 15 knots of *R*_*f*_, *C* and *D*), coupled through 56 000 cells, with discrete parameters (*K*_*g*_ on 9 values) that a gradient method cannot handle.

With the weights frozen, the logarithm acts on each age term separately, *Q* = ∑_c_ *∑* _*a*_ *w*_*ca*_ log *P* (y_*c*_ | *t*_*a*_, *θ*), and in the multinomial form, log *P* (y_*c*_ | *t*_*a*_, *θ*) = ∑ _*g*_ *y*_*cg*_ log *ψ*_*g*_(*t*_*a*_) + const, the sum over cells can be done once and for all:

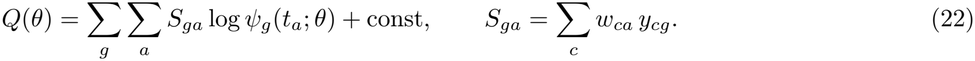

Three things follow.

- *Compression*. The data enter only through *S*_*ga*_, a 1134 × 64 table computed once per iteration. Everything the M-step tries afterwards, some 3000 grid points per TU and three passes, is evaluated on this table, never on the cells.
- *Decoupling*. With *ψ*_*g*_ = *m*_*g*_*/ ∑* _*h*_ *m*_*h*_, the coupling between TUs is reduced to the common denominator *M* (*t*_*a*_) = ∑_*h*_ *m*_*h*_(*t*_*a*_), which is held at its current value while each TU’s *γ*_*g*_, *K*_*g*_, *t*_*g*_ and deviation are optimized on their own (and refreshed between passes). The prefactors have a closed-form fixed point. The problem becomes 1134 small problems plus one for the knots and one for *C, D*.
- *Grids. K*_*g*_ is chosen among 9 values and *γ*_*g*_, *t*_*g*_ on grids by direct comparison of (22), which a gradient method on ℒ could not do.

#### The multinomial form of *Q* makes the EM procedure approximate

The fit uses the Dirichlet-multinomial in the E-step and in the marginal likelihood, and the multinomial form of *Q* in the M-step; here we explain why and what the substitution costs. The Dirichlet-multinomial log-likelihood of the counts of a cell is (11), whereas the multinomial with the same fractions gives

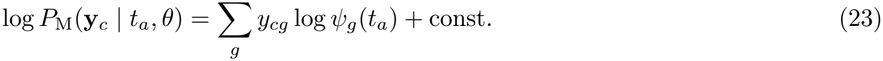

Both can be put into *Q* = ∑ _*c*_ ∑_*a*_ *w*_*ca*_ log *P* (y_*c*_ | *t*_*a*_, *θ*). The difference is what happens to the sum over cells.

##### Multinomial: the sum over cells disappears

Because (23) is linear in the counts, the sum over cells can be carried out before any parameter is varied. This gives (22), and the table *S*_*ga*_ is all the M-step needs.

##### Dirichlet-multinomial: the sum over cells stays

In (11) the counts sit inside log Γ(*y*_*cg*_ + *αψ*_*g*_), which is not linear in 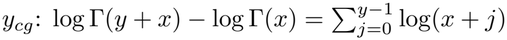, a different function of *x* = *αψ*_*g*_ for every value of *y*. The sum over cells cannot be pulled through, and

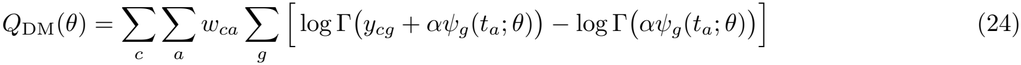

has to be re-summed over the 56 000 cells each time a parameter changes, that is, at each of the ∼3000 grid points of each of the 1134 TUs in each of the three passes of every iteration. The E-step performs this sum once per iteration; the DM M-step would perform it some 10^7^ times.

##### What the two forms ask of the parameters

Differentiate with respect to log *ψ*_*g*_(*t*_*a*_), treating the fractions as free for the moment. The multinomial score of one cell is *y*_*cg*_. The DM score is

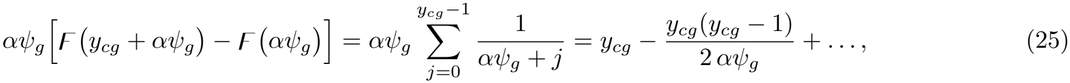

(ϝ the digamma function, ϝ(*x*) = d log Γ(*x*)*/*d*x*). For the well-expressed TUs, where *αψ*_*g*_ ≫ *y*_*cg*_, the DM score is the multinomial score up to a relative correction of order *y*_*cg*_*/αψ*_*g*_; the two M-steps then ask for the same fractions. The correction matters in two places only: for cells with many counts of a TU, whose contribution the DM compresses (this is the saturation of information with *N*_*c*_ noted in the Methods, a factor near (1 + *α*)*/*(*N*_*c*_ + *α*), 1.5% for a median *E. coli* cell of 150 counts), and for TUs with *αψ*_*g*_ *<* 1, where each count beyond the first weighs less than the first. In both cases the correction re-weights cells against each other; it does not move the fractions the fit aims at, because both distributions have the same mean count *N*_*c*_*ψ*_*g*_(*t*_*a*_), so that the multinomial M-step is an unbiased (moment-matching) estimator of the DM fractions.

Because of this substitution the EM procedure is no longer exact: an M-step is not guaranteed to increase the Dirichlet-multinomial marginal likelihood. In practice it does. In the 36 fits of the two halves of the real data (null, free and cross fits of both organisms), the marginal likelihood increased in 454 of the 455 iterations; the single exception is a decrease of 7 log-units in a fit that gained 980 in total. The approximation therefore saves the cost of a Dirichlet-multinomial M-step without affecting the convergence of the fit. The recovery of the input *R*_*f*_ (*t*) on synthetic cells with Dirichlet-multinomial counts (Supplementary Note 3) shows that it does not bias the result either.

